# PLM-EditBench: Disentangling Where to Edit and How to Update in LLM-Guided Parameter Modification of Protein Language Models

**DOI:** 10.64898/2026.12.18.775061

**Authors:** Mutian Liu, Zhenghang Chen

## Abstract

A large language model (LLM) can choose which parameters of a protein language model to edit and how to update them. We introduce PLM-EditBench to measure the contribution of each decision across four protein language models and 20 non-generative prediction tasks comprising 25,236 test items. We compare updates at matched locations and vary location while holding the update rule fixed. Across 18 primary tasks, LLM-designed updates followed by 32 gradient steps improved the mean score by 2.248 percentage points over a fixed gradient protocol. Task-level differences were positive on all 18 tasks. Without gradients, the mean advantage was 1.582 points. On nine tasks, LLM selection changed mean scores by at most 0.214 points relative to always editing the output layer (readout). Keeping the readout location fixed and changing the update protocol yielded gains of 1.225 points without gradients and 2.724 points with gradients. On the same subset, updating the final attention layer and readout together outperformed 32-step full fine-tuning by 0.539 points but trailed ridge regression on frozen features by 0.785 points. The largest deficit occurred in fold classification. For the LLM and training budget tested here, the update protocol had a larger effect than the choice of edit location.

## 1. Introduction

Protein language models (PLMs) learn sequence representations that support predictions of protein structure and function (Rives et al., 2021; Lin et al., 2023; Elnaggar et al., 2022; Madani et al., 2023; Nijkamp et al., 2023; Su et al., 2024; Hayes et al., 2025). A new task may require only a fitted output layer, which we call the readout. Alternatively, adapting the encoder can change the representations themselves. These approaches can produce similar scores while changing very different parts of the model.

Weight-space programming lets a large language model (LLM) inspect a summary of the fitting data and propose a numerical rule for changing model parameters (Takehi et al., 2026; Li et al., 2026). As in program search (Romera-Paredes et al., 2024), the quality of a proposed rule and the process that selects it can both affect the outcome. Here the LLM can also choose where to apply its rule. A gain over the starting model alone cannot distinguish these contributions.

Consider a fold classifier that scores proteins by similarity to normalized prototypes. Replacing it with a linear classifier changes the scoring rule even if the encoder stays frozen. This choice can reverse the ranking of two adaptation methods. We therefore compare updates at matched locations, check that the specified parameters change, and measure how much the choice of classifier affects the result. To limit selection bias, the proposer receives fitting summaries and no test scores (Pineau et al., 2021; Kapoor & Narayanan, 2023).

PLM-EditBench pairs four models with 20 tasks covering structure, function, localization, stability and molecular interactions. We consider four candidate parameter groups: input embeddings (*E*), final attention (*T*), terminal normalization (*N*) and the readout (*H*). Most tasks support all 15 nonempty combinations. Tasks 02 and 14 bypass *N* and retain seven combinations each. Across models, these choices yield 1,136 valid task–model–mask combinations, or cells. The primary analysis covers 1,016 cells across 18 biological tasks with percentage scores. We report a synthetic task and a continuous distance task separately.

### Study design and findings

We compare fixed and LLM-designed updates with and without gradient steps in every cell. We then hold the update rule constant and vary the location selector on nine tasks. These experiments address three questions.

- **How much does the update rule matter?** At matched locations, the LLM protocol improved mean scores by 2.248 percentage points (pp) with gradients and 1.582 pp without gradients on the 18 primary tasks. On the nine-task subset, replacing a fixed readout mask with an LLM-selected mask changed the means by +0.061 and −0.214 pp, respectively.
- **How much does the encoder contribute?** Editing the readout alone improved the primary mean by 6.675 pp with gradients and 6.599 pp without them. Adding final attention to the readout raised the gradient-based mean by a further 0.123 pp.
- **How strong are simpler alternatives?** On the nine-task subset, LLM updates to final attention and the readout surpassed LoRA by 1.689 pp and full fine-tuning by 0.539 pp at 32 steps. Ridge regression on frozen features scored 0.785 pp higher than the LLM protocol.

## 2. Related Work

### PLMs and Protein Benchmarks

Self-supervised PLMs such as ESM-1b/1v (Rives et al., 2021; Meier et al., 2021), MSA Transformer (Rao et al., 2021), ProtT5 (Elnaggar et al., 2022), ESM-2 (Lin et al., 2023), ProGen2 (Nijkamp et al., 2023), SaProt (Su et al., 2024), and ESM3 (Hayes et al., 2025) learn sequence representations. Benchmarks such as TAPE (Rao et al., 2019), FLIP (Dallago et al., 2021), PEER (Xu et al., 2022), ProteinGym (Notin et al., 2023), FLIP2 (Didi et al., 2026), and fold suites (Hou et al., 2018; Chen et al., 2026) measure performance across diverse prediction tasks. Related resources and methods include NetSurfP-2.0 (Klausen et al., 2019), CATH (Sillitoe et al., 2021), DeepLoc 2.0 (Thumuluri et al., 2022), Meltome (Jarzab et al., 2020), HuRI (Luck et al., 2020), DeepFRI (Gligorijević et al., 2021), CLEAN (Yu et al., 2023), and P2Rank/COACH420 (Krivák & Hoksza, 2018). PLM-EditBench uses 20 fixed test panels to compare how parameter updates affect performance. We document splits and the information available during fitting (Gebru et al., 2021; Pineau et al., 2021; Kapoor & Narayanan, 2023).

### PEFT and Readout Probing

A linear probe or ridge regression (Hoerl & Kennard, 1970) fits a readout on frozen features. Alternatives include adapters (Houlsby et al., 2019), prefix tuning (Li & Liang, 2021), BitFit (Ben Zaken et al., 2022), LoRA (Hu et al., 2022), IA^3^ (Liu et al., 2022) and LayerNorm tuning (Zhao et al., 2024). Optimizers include Adam and AdamW (Kingma & Ba, 2015; Loshchilov & Hutter, 2019). Because fine-tuning can distort pretrained features (Kumar et al., 2022), our nine-task comparison includes both frozen and trainable encoders.

### Model Editing and Weight-Space Programming

Interventions in neural networks span hypernetworks (Ha et al., 2017), learned optimizers (Metz et al., 2022), activation steering (Vig et al., 2020; Turner et al., 2023; Zou et al., 2023), factual editing (ROME/MEMIT/MEND; Meng et al., 2022; 2023; Mitchell et al., 2022), task arithmetic (Ilharco et al., 2023), and LLM weight-space programming (Takehi et al., 2026; Li et al., 2026). We vary edit location and update rule separately and check each edited tensor.

## 3. PLM-EditBench: Design and Strict Protocol

### 3.1 Tasks, Backbones, and Metrics

PLM-EditBench (Figure 1; Table 1; Supplementary Table S1) evaluates **20 non-generative protein tasks** (01–20, **25**,**236 items**) in three groups. The supplementary tables sometimes add a suffix B to a task ID. For example, 15B is Task 15. (1) **Primary 18-task percentage cohort (23**,**047 items, 1**,**016 cells):** Tasks 01–11, 13–14, 16–20 spanning structure/geometry, function/localization/stability, and interactions (Task `09` averages Swiss-Prot `09S` and HPA `09H` 50/50 by balanced accuracy), built from NetSurfP 2.0 (Klausen et al., 2019), CATH (Sillitoe et al., 2021), DeepLoc 2.0, Meltome, HuRI, and *B*-factors; (2) **Synthetic composition diagnostic (Task 12, 1**,**327 items, 60 cells):** ranking eight-character strings by amino-acid diversity reported separately and in 19-task sensitivity (*n*=1, 076); and (3) **Continuous distance (Task 15, 862 items, 60 cells):** lower-bounded intra-chain distance scored by equal-weighted exact MAE and one-sided lower-bound error (↓). We evaluate **4 PLMs**: **ESM-2 35M/150M/650M** (Lin et al., 2023) and **ProtT5-XL** (Elnaggar et al., 2022), each starting from a frozen shared origin (`C0000/B0`) with identical splits, summaries, readout geometry, and seed 760.

**Figure 1.**
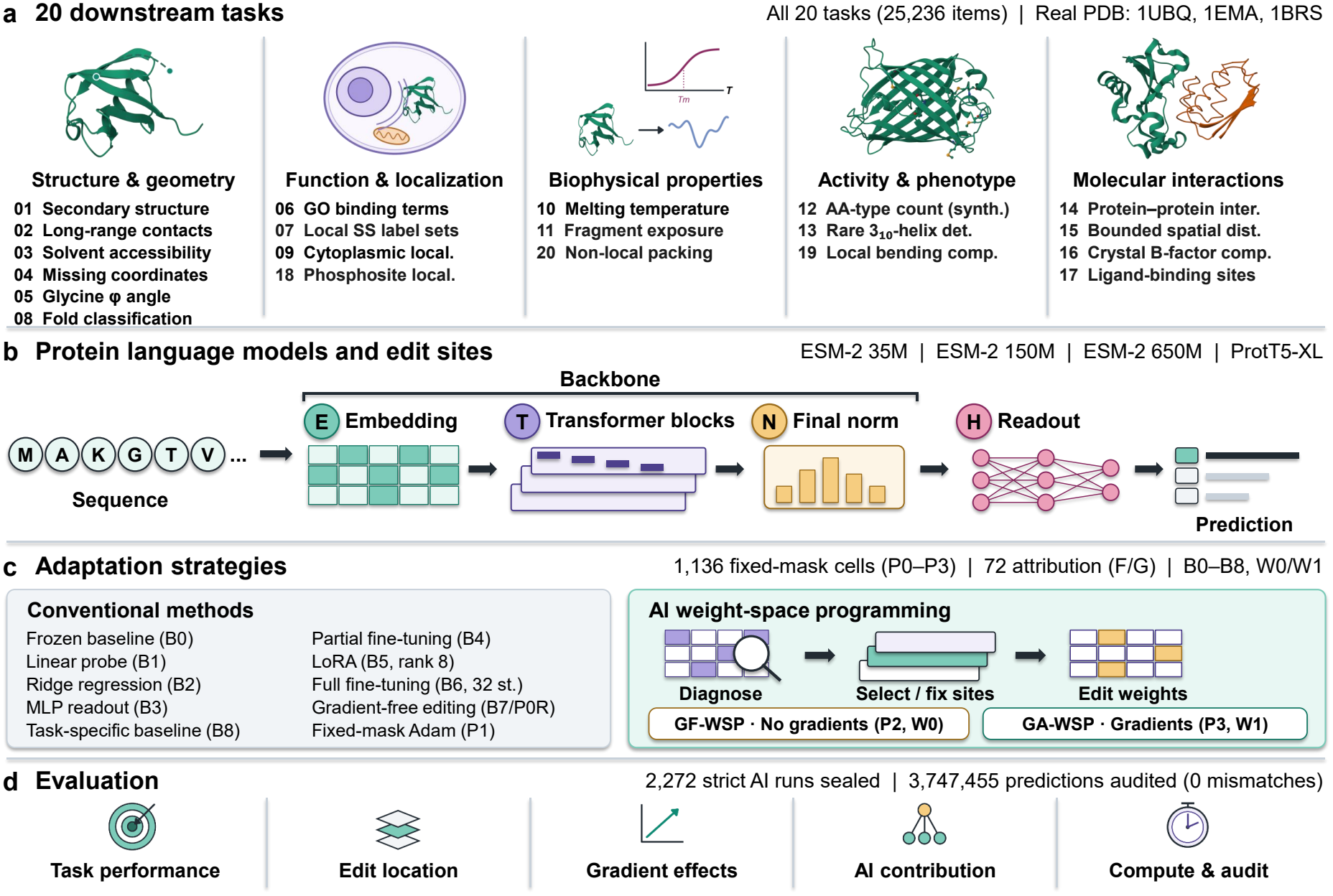
PLM-EditBench design. (a) Twenty tasks cover 25,236 test items. Protein structures illustrate the types of observations. (b) Four models and four parameter groups define candidate locations. The structures shown are PDB entries 1UBQ, 1EMA and 1BRS. (c) The four fixed-location protocols compare conventional and LLM-designed updates with and without gradient steps. (d) Evaluation includes task scores, location and update comparisons, resource use and prediction checks.

**Table 1.** Summary of all 20 PLM-EditBench tasks by domain and metric unit (full per-task details in Supplementary Table S1).

| Domain / Cohort (Task IDs) | Tasks | Items | Cells | Metric |
|---|---|---|---|---|
| Structure (01–05,07,08,13,19)<sup>†</sup> | 9 | 12,435 | 508 | Acc./Set |
| Func./loc./stab. (06,09–11,18,20) | 6 | 8,212 | 360 | Acc./Bal. |
| Interactions/*B*-factor (14,16,17)<sup>†</sup> | 3 | 2,400 | 148 | Acc. |
| **Primary tasks** | **18** | **23,047** | **1,016** | **% / pp** |
| Synthetic composition (12) | 1 | 1,327 | 60 | Acc. |
| Continuous distance (15) | 1 | 862 | 60 | LogErr↓ |
| **All tasks (4 models)** | **20** | **25,236** | **1,136** |  |

<sup>†</sup>Tasks 02 and 14 bypass *N* (7 masks each); Task 08 retains 5 out-of-vocabulary items (5/2,831≈0.18 pp max impact, shared denominator across all arms).

### 3.2 Factorial Target-Position Space

Each model exposes four disjoint parameter groups encoded as a 4-bit mask C*b*_*E*_*b*_*T*_ *b*_*N*_ *b*_*H*_ : *E* (20 standard amino-acid embedding rows), *T* (final Transformer layer attention output projection; last-layer *Q, K* on attention-direct Task 02), *N* (final layer-normalization scale vector; bypassed on Tasks 02 and 14, excluding 64 mask combinations across models, or 256 arm runs), and *H* (original task readout matrix, optional bias where present). Excluding C0000, 18 tasks ×15 masks + 2 tasks ×7 masks across 4 backbones yield **1**,**136 valid cells** (**4**,**624** distinct configurations: 80 shared origins + 4,544 arm runs).

### 3.3 Strict Four-Arm Protocol, Formula DSL, and Verification

At each of the 1,136 valid cells, PLM-EditBench compares four fixed-position arms in a 2×2 design (Updater × Gradient):

- `P0 / P0R` **(Traditional Gradient-Free):** Fixed deterministic per-module rules without feedback tuning: 2% shrinkage of the top centered PC on *E*; 2% shrinkage of the top-2 singular components on *T* ; alternating *±*1% channel scaling on *N* ; and standardized closed-form ridge (*λ*=0.05 *n*_fit_) on *H*. Because original P0 altered Task 08’s normalized prototype head into a standardized ridge head, we use structure-matched P0R (preserving normalized inner-product geometry via ridge *λ*=0.1) on Task 08’s 32 *H*-containing cells, reporting original P0 as sensitivity.
- `P1` **(Traditional Gradient-Based):** One epoch over adaptation-fit data shuffled with seed 760 into 32 equal mini-batches (1 Adam step/batch, dropout off; *β*_1_=0.9, *β*_2_=0.999, *ϵ*=10^−8^, wd=0) restricted to the target mask, with RMS-scaled learning rates (10^−3^ rms(*W*_0_) backbone, 10^−2^ rms(*W*_0_) head, bias matching its head; no validation tuning).
- `P2` **(Strict AI Gradient-Free):** Isolated LLM formulas written in a restricted weight-formula DSL (below), forbidden from using gradients, derivatives, Jacobians, or finite differences.
- `P3` **(Strict AI Forced-Gradient):** Isolated LLM DSL formulas for every masked tensor followed by forced 32-step Adam on all masked tensors using the original objective and LLM-chosen per-tensor learning rates.

#### Read-Only Fitting Summary and Weight-Formula DSL

Each LLM session receives only a read-only JSON summary computed on the adaptation-fit split (zero test items, zero raw sequences): per-class recall and origin score quantiles (`class_fit`), fit accuracy and margin quantiles (`gap_quantiles`), sequence-length and label-count quantiles, frozen feature scales (`x_rms`, column std quantiles), and per-tensor shapes/means/RMS/quantiles (`tensor_stats`). Proposals must be expressed in a bounded elementwise DSL ( ≤420 chars and 145 AST nodes per formula; no general code, indexing, or matrix multiply) exposing origin/current tensors (W0, W), AA frequencies (freq) on *E*, readout channel norms (imp) on *N*, elementwise/reduction ops (`rms, cnorm` [column *l*_2_-norm], clip, tanh). For *H* and the bias, the language also permits fitting-set statistics (`xm, sd, corr, proto`, mean-calibration bias `cal`) plus at most two closed-form linear solvers (`ridge(a), sridge(a), anchor(a), sranchor(a)`, *a* ∈[10^−10^, 10^6^]). All updates are projected onto mandatory relative Frobenius caps (body ≤ 0.5, head ≤ 5, bias ≤ 5).

#### Strict Per-Tensor Adherence, Revisions, and Audit Notes

The strict protocol excludes identity maps, placeholders, out-of-mask edits, and bare solver-only shortcuts: every masked tensor must receive an explicit formula with nonzero post-projection delta, and under `P3` a finite nonzero gradient and post-gradient delta. Two initial 9-task failures (`06-650-P3-C1001, 10-150-P3-C1101`, ineffective optional bias gradients) were locally revised on identical panels/origins with bias fixed across all four arms, yielding **2**,**272/2**,**272 complete strict AI runs** (0 missing). On `11-35M-P3-C0001`, a Round-2 check falsely flagged a norm cap (actual ≈ 1.014 × *<*1.5 ×). Sensitivity checks excluding both revised blocks (*n*=1, 014) or the Task 11 block (*n*=1, 015) give mean differences of +2.255 and +2.248 pp, respectively, for P3 versus P1.

### 3.4 Decision Attribution and Standard Baselines (9-Task Subset)

On a 9-task diagnostic subset (`01–06`, `08–10;` *n*=36 pairs), 72 decision-attribution trials separate *where to edit* from *how to update*: `F0/G0` (deterministic random mask from a SHA-256 hash of PLM-FIX-760, task and model + traditional P0/P1), `F1/G1` (fixed readout *H*, C0001 + P0/P1), `F2/G2` (isolated LLM picks one valid mask, evaluated with P0/P1 by hash), and `F3/G3` (fixed *H* + earlier isolated AI, alongside strict P2/P3 at C0001). We also benchmark nine reference methods (`B0` origin, `B1` linear probe, `B2` ridge, `B3` 128-unit GELU MLP, `B4` partial FT [P1 *T* +*H*], `B5` rank-8 LoRA + readout [32 steps], `B6` full FT [32 steps], `B7` traditional no-grad, `B8` task-specific control) and autonomous isolated arms (`W0` no-grad, `W1` grad-permitted), which share the same isolated evaluation protocol (seed 760, single candidate) and differ from `P2/P3` only by permitting autonomous layer/tensor selection without mandating nonzero edits on a fixed mask.

### 3.5 LLM sessions, verification and aggregation

We used one LLM, `gpt-6.3-astra`, for 2,272 fixed-location proposals and 72 location selections.^1^ Each session produced one candidate with seed `760`. Sessions had no file tools, prior session history or earlier scores. The protocol allowed one development query and two rounds. The second round checked execution receipts only. The runner checked file access and hashes of frozen weights and reserved an idle GPU for each job. The recorded sealing and unsealing times were 21:32:07 and 21:32:15 on 17 December 2026 (UTC+8). A CPU check of 3,747,455 predictions recorded no mismatches (Supplementary Appendix F).

#### Averaging across tasks and models

The same test items recur across masks. We first average the two Task 09 panels with equal weight. For each task and model, we average paired differences across the applicable masks, then average over the four models and finally over tasks. Each task thus has equal weight even when it supports fewer masks. Fixed-mask comparisons omit the averaging over masks. We report leave-one-out (LOO) ranges and 95% intervals from 20,000 resamples. These summaries describe variation in this benchmark with a single seed. Sensitivity analyses use 19 percentage tasks, 15 source groups, the seven common masks, or the remaining cells after excluding specific revisions.

## 4. Core Empirical Findings

### 4.1 Fixed-Position AI vs. Traditional Updates

Across the 18 primary tasks, the mean paired difference between `P3` and `P1` was +2.248 pp (LOO [+2.098, +2.378], 95% interval [+1.644, +2.850]). The difference was positive for every task after averaging over models and masks. At the cell level, P3 won 828 comparisons, tied 32 and lost 156 (Table 2, Figure 2). Adding the synthetic task gave a 19-task mean of +2.144 pp across 1,076 cells. For Task 15, mean log error fell from 0.0909 to 0.0871 and decreased on all four models.

**Figure 2.**
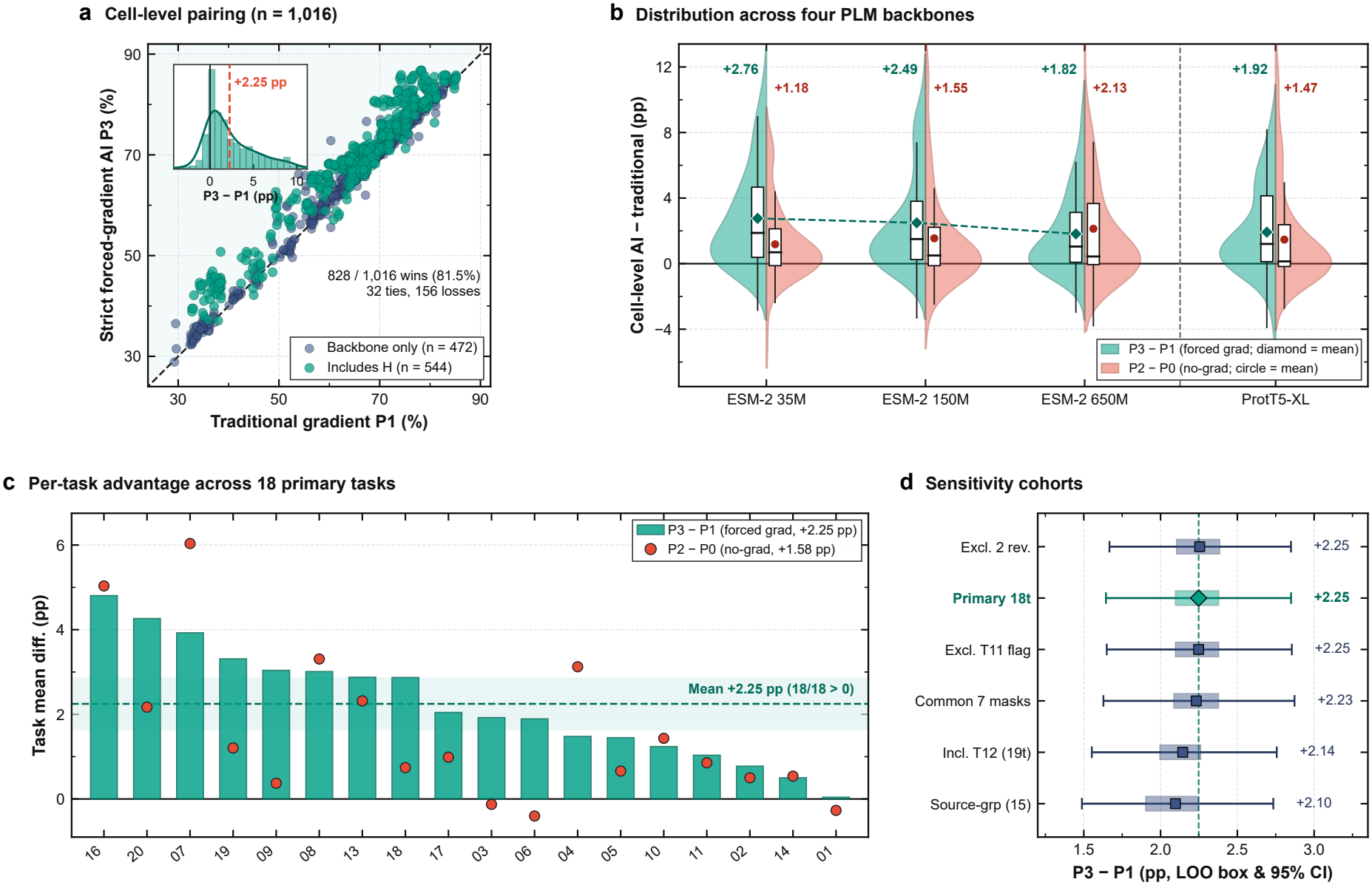
Paired comparisons on the 18 primary tasks. (a) Scores for 1,016 matched cells under fixed and LLM-designed gradient protocols. (b) Distributions by model, with means marked by diamonds for gradient updates and circles for gradient-free updates. (c) Task means for both contrasts. (d) Sensitivity to the set of tasks, sources and masks included. Boxes show leave-one-out ranges and bars show 95% resampling intervals.

**Table 2.**
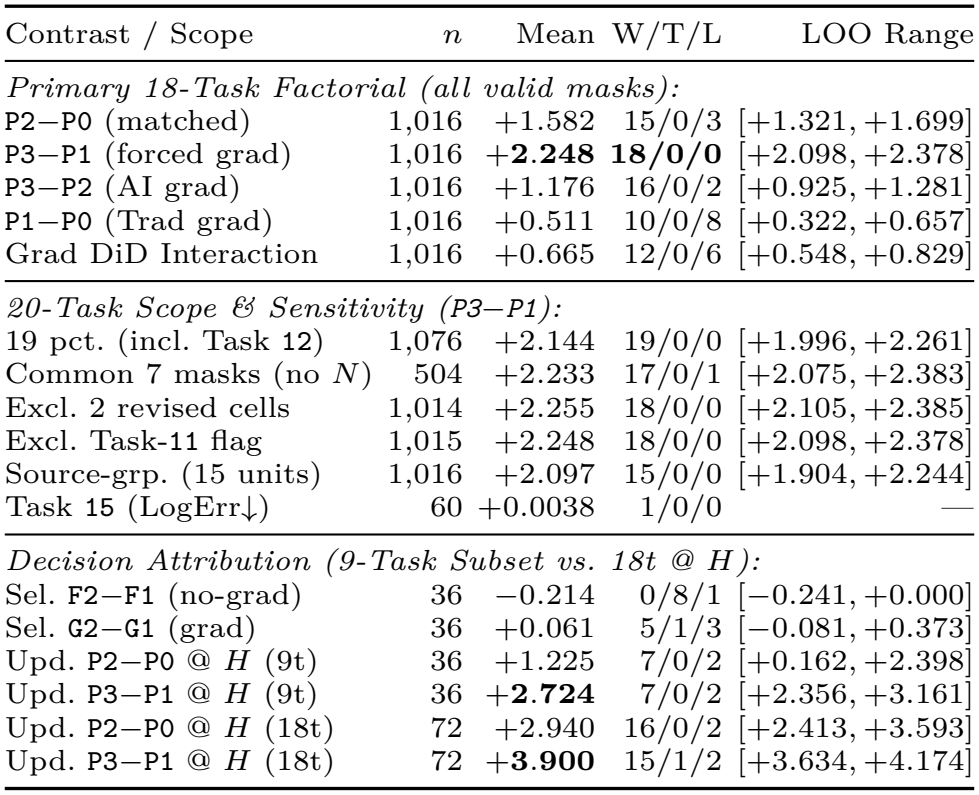
Paired differences in percentage points, except for Task 15 (reduction in log error). *n* counts cells or task–model pairs. Wins, ties and losses count tasks, or source groups in the grouped analysis.

| Contrast / Scope | *n* | Mean | W/T/L | LOO Range |
|---|---|---|---|---|
| *Primary 18-Task Factorial (all valid masks):* |  |  |  |  |
| P2−P0 (matched) | 1,016 | +1.582 | 15/0/3 | [+1.321, +1.699] |
| P3−P1 (forced grad) | 1,016 | +**2.248** | **18/0/0** | [+2.098, +2.378] |
| P3−P2 (AI grad) | 1,016 | +1.176 | 16/0/2 | [+0.925, +1.281] |
| P1−P0 (Trad grad) | 1,016 | +0.511 | 10/0/8 | [+0.322, +0.657] |
| Grad DiD Interaction | 1,016 | +0.665 | 12/0/6 | [+0.548, +0.829] |
| *20-Task Scope & Sensitivity (P3−P1):* |  |  |  |  |
| 19 pct. (incl. Task 12) | 1,076 | +2.144 | 19/0/0 | [+1.996, +2.261] |
| Common 7 masks (no *N*) | 504 | +2.233 | 17/0/1 | [+2.075, +2.383] |
| Excl. 2 revised cells | 1,014 | +2.255 | 18/0/0 | [+2.105, +2.385] |
| Excl. Task-11 flag | 1,015 | +2.248 | 18/0/0 | [+2.098, +2.378] |
| Source-grp. (15 units) | 1,016 | +2.097 | 15/0/0 | [+1.904, +2.244] |
| Task 15 (LogErr↓) | 60 | +0.0038 | 1/0/0 | — |
| *Decision Attribution (9-Task Subset vs. 18t @ H):* |  |  |  |  |
| Sel. F2−F1 (no-grad) | 36 | −0.214 | 0/8/1 | [−0.241, +0.000] |
| Sel. G2−G1 (grad) | 36 | +0.061 | 5/1/3 | [−0.081, +0.373] |
| Upd. P2−P0 @ *H* (9t) | 36 | +1.225 | 7/0/2 | [+0.162, +2.398] |
| Upd. P3−P1 @ *H* (9t) | 36 | +**2.724** | 7/0/2 | [+2.356, +3.161] |
| Upd. P2−P0 @ *H* (18t) | 72 | +2.940 | 16/0/2 | [+2.413, +3.593] |
| Upd. P3−P1 @ *H* (18t) | 72 | +**3.900** | 15/1/2 | [+3.634, +4.174] |

Across backbones (Figure 2b), `P3-P1` is positive on every model: +2.761 **pp** (35M, 17/18), +2.493 **pp** (150M, 18/18), +1.817 **pp** (650M, 17/18), and +1.921 **pp** (ProtT5-XL, 17/18), narrowing monotonically with ESM-2 capacity. Sensitivity slices remain stable (Figure 2d): +2.233 pp on common 7 masks (*n*=504), +2.097 pp under 15-source-unit grouping (15/15), and +2.255/+2.248 pp excluding revised (*n*=1, 014) or Task-11 (*n*=1, 015) blocks. The largest task-level differences occurred on Tasks 16, 20, 07 and 19 (Figure 2c).

Without gradients, `P2` outperformed the structure-matched comparator by 1.582 pp on average (15/18 tasks, 654 wins, 64 ties and 298 losses across 1,016 cells). The LOO range was [1.321, 1.699] pp and the 95% interval was [0.837, 2.429] pp. Including Task 12 gave 1.669 pp (16/19 tasks). On Task 15, log error decreased by 0.0053. Mean gains were 1.184, 1.548 and 2.130 pp for the three ESM-2 models in increasing size order and 1.468 pp for ProtT5-XL. Changing the comparator on Task 08 from the matched readout to the original `P0` readout reversed the difference from +3.307 to −12.554 pp.

### 4.2 Readout Dominance vs. Backbone Edits

How much of the adaptation gain comes from modifying the readout *H* versus backbone modules (*E, T, N*)? Figure 3a (full numerical breakdown in Supplementary Material (Appendix B, Table S2)) reports mean gains over the shared origin `B0` (`C0000`, absolute 18-task mean 62.660%) alongside paired marginal module additions:

**Figure 3.**
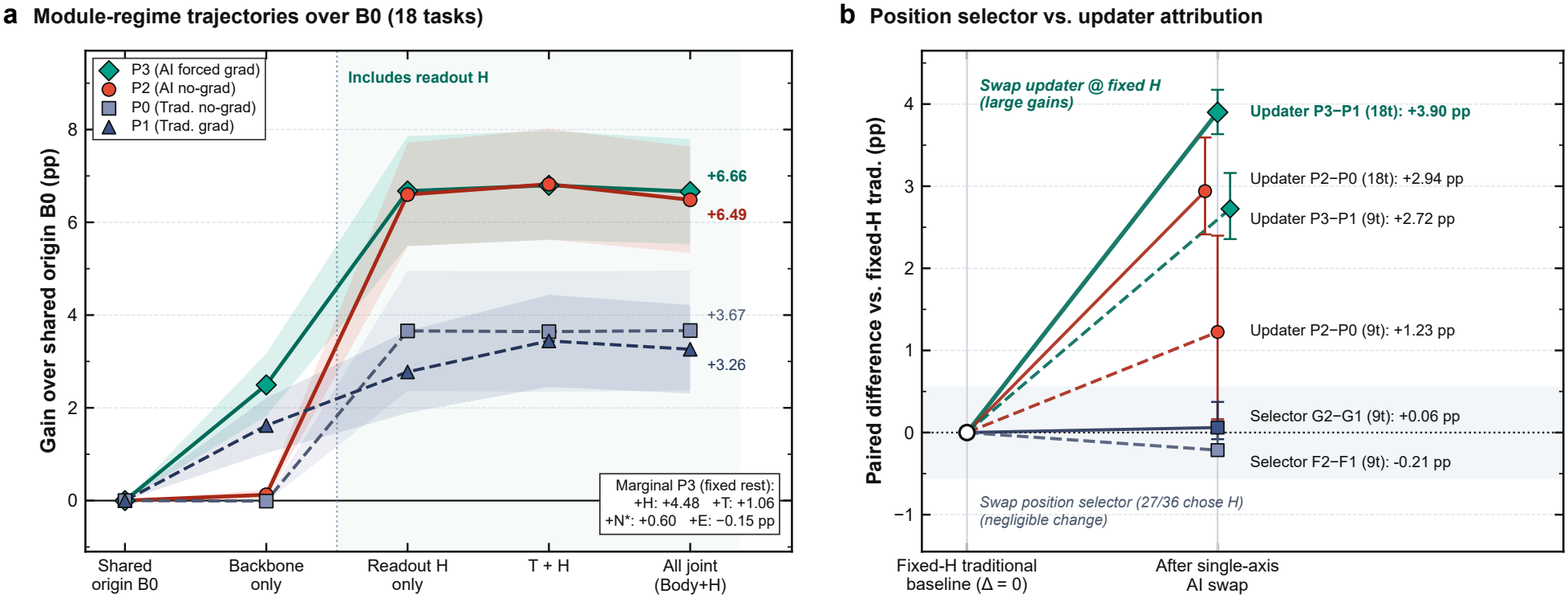
Module contributions and location selection. (a) Gain over the shared starting model on 18 tasks. Bands show one standard error of the mean. (b) Paired differences from the fixed-readout baseline. Location comparisons use nine tasks. Update comparisons show both nine- and 18-task means. Bars indicate leave-one-out ranges.

1. **Readout** *H* **accounts for most of the mean gain**. Editing *H* alone lifts performance over `B0` by +6.599 pp under `P2` (69.259%) and +6.675 pp under P3 (69.335%). Backbone-only edits yield near-zero gain when gradient-free ( −0.010 pp `P0`, +0.126 pp `P2`) and moderate gain when gradient-based (+1.618 pp `P1`, +2.495 pp `P3`).
2. **Adding terminal attention (***T* +*H***) offers a small increment**. Relative to *H* alone, *T* +*H* (C0101) improves `P3` by +0.123 pp (11/18 tasks, LOO [ −0.016, +0.292], absolute 69.457%) and P2 by +0.223 pp (9/18 tasks, LOO [ − 0.200, +0.331]). Across all joint backbone+*H* masks, the average difference over *H* alone is −0.013 pp under `P3` (10/18) and − 0.114 pp under `P2` (6/18).
3. **Expanding to all four modules adds little on average**. On the 16 primary tasks supporting *N*, editing all four modules (`C1111`) matches *T* +*H* under `P3` (+0.002 pp, 7/16 tasks) and trails *T* +*H* under `P2` by − 0.654 pp (4/16 tasks). Paired marginal module additions (holding the remaining three bits fixed) confirm this hierarchy under P3: adding *H* yields +4.475 **pp** (18/18 tasks), *T* yields +1.058 pp (15/18), *N* yields +0.595 pp (16/16), whereas adding embeddings *E* is negative at −0.151 pp (5/18 tasks).

### 4.3 Gradient Access and Protocol Interaction

Across 1,016 primary cells, `P3` exceeded `P2` by 1.176 pp (16/18 tasks, 676 wins, 27 ties, 313 losses, LOO [+0.925, +1.281]). The difference was largest for backbone-only masks (+2.369 pp, 18/18 tasks). It was smaller for the readout alone (+0.076 pp, 8/18) and for joint masks (+0.177 pp, 11/18). The corresponding contrast for fixed rules, `P1` minus `P0`, was +0.511 pp (10/18). The resulting interaction was +0.665 pp (12/18, LOO [+0.548, +0.829], 95% interval [+0.047, +1.267]). It was positive for three models and negative for ESM-2 650M ( − 0.314 pp). Because the protocols also differ in initialization and learning-rate selection, the interaction describes a difference between complete protocols.

### 4.4 Decision Attribution: Position Selection vs. Update Authoring

On the nine-task subset, we first held the conventional update fixed (Table 2, Figure 3b). Relative to always selecting the readout, LLM selection changed the mean by − 0.214 pp without gradients (0 wins, 8 ties, 1 loss) and +0.061 pp with gradients (5 wins, 1 tie, 3 losses, LOO [ − 0.081, +0.373]). In the gradient-free condition the LLM selected the readout alone in 27 of 36 cases. Relative to random selection, the differences were +2.289 and +0.039 pp.

Next we held the readout mask fixed. The earlier LLM protocols improved the mean by 0.926 pp without gradients and 2.185 pp with gradients (`F3` versus `F1` and `G3` versus `G1`). The corresponding strict comparisons yielded 1.225 and 2.724 pp on nine tasks and 2.940 and 3.900 pp on 18 tasks. In the nine-task comparison, changing the update protocol had a larger effect on the mean than changing the location selector.

### 4.5 Comparison Against Standard Baselines and Formula Anatomy

We compare methods on the same nine tasks and four backbones (Table 3, Figure 4a). Table S5 gives the scores for each backbone. We distinguish ridge regression on frozen features (`B2`) from linear probing followed by fine-tuning (LP-FT), which uses a ridge solution as the starting point for 32 Adam steps.

**Figure 4.**
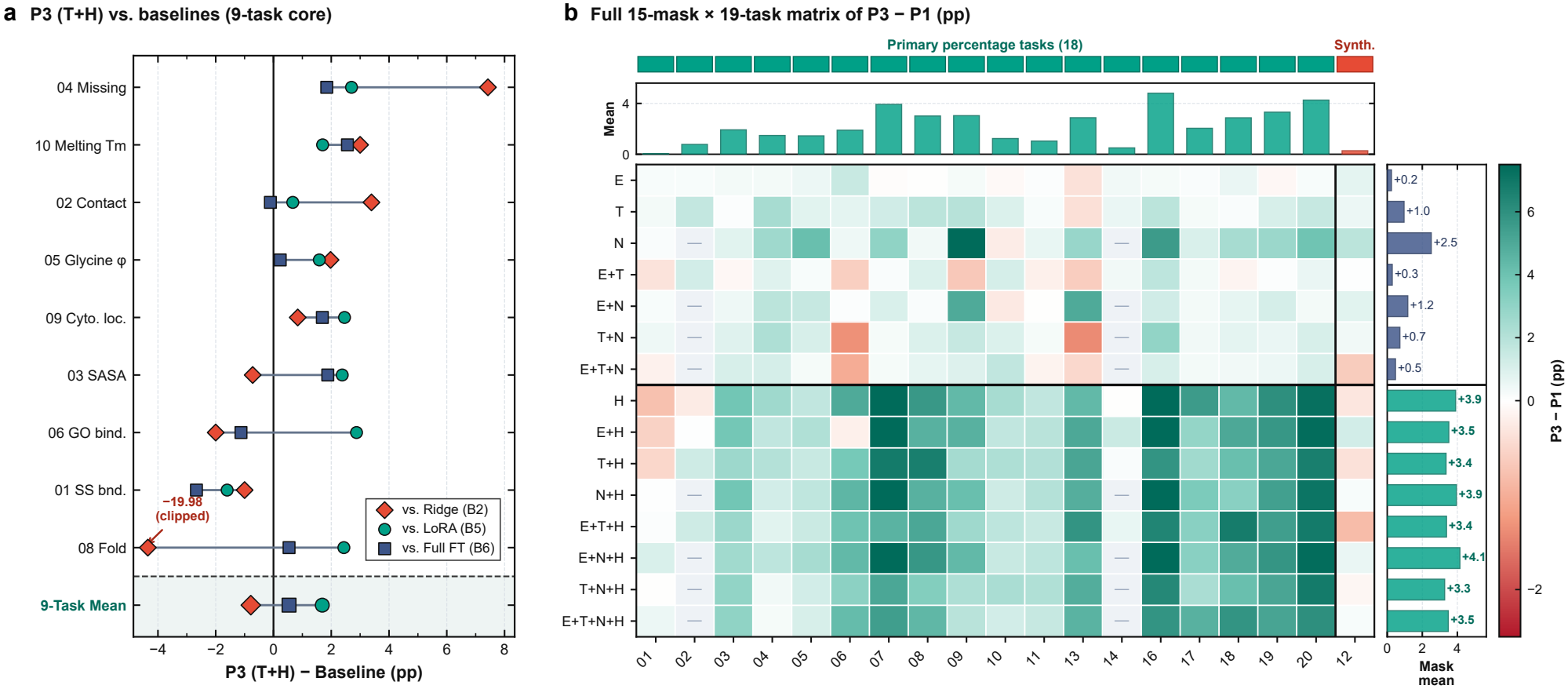
Standard baselines (9-task core) and 15-mask × 19-task matrix. **(a**) Diverging dotplot of P3 (*T* +*H*) minus Ridge (`B2`), LoRA (`B5`), and 32-step Full FT (`B6`). (**b**) Complete `P3-P1` heatmap (pp, averaged over models) grouped by readout-free vs. readout-including masks and cohort (primary vs. synthetic), with top/right marginal means (dashes mark inapplicable masks).

**Table 3.** Fixed-position AI (*H, T* +*H*), autonomous AI (`W0, W1`), and explicit LP-FT controls minus standard baselines (*n*=36, pp). Full 9-baseline means (%): `B0` 63.758, `B1` 70.357, `B2` 71.943, `B3` 60.113, `B4` 68.717, `B5` 69.468, `B6` 70.619, `B7` 63.781, `B8` 66.098.

| Method (Abs. %) | vs. B0 | vs. B2 | vs. B5 | vs. B6 |
|---|---|---|---|---|
| Fixed *H*, P2 (69.860) | +6.103 | −2.082 | +0.392 | −0.758 |
| Fixed *H*, P3 (70.609) | +6.852 | −1.333 | +1.141 | −0.009 |
| Fixed *T*+*H*, P2 (70.683) | +6.925 | −1.260 | +1.215 | +0.064 |
| Fixed *T*+*H*, P3 (71.158) | +7.400 | −0.785 | +1.689 | +0.539 |
| Auto. W0 (70.167) | +6.409 | −1.776 | +0.699 | −0.452 |
| Auto. W1 (71.282) | +7.525 | −0.660 | +1.814 | +0.664 |
| Matched LP-FT *H* (68.453) | +4.695 | −3.490 | −1.015 | −2.166 |
| Matched LP-FT *T*+*H* (68.553) | +4.796 | −3.389 | −0.915 | −2.065 |
| B2-init LP-FT *T*+*H* (71.760) | +8.002 | −0.183 | +2.292 | +1.141 |

With the final attention layer and readout selected, `P3` averaged 71.158%. It exceeded rank-8 LoRA by 1.689 pp (8/9 tasks, 32/36 pairs, LOO [1.541, 2.101]) and full fine-tuning by 0.539 pp (6/9 tasks, 21/36 pairs, LOO [0.286, 0.940]). All three used 32 gradient steps. The autonomous protocol `W1` averaged 71.282%.

Ridge regression on frozen features had the highest nine-task mean (71.943%). Although `P3` at *T* +*H* scored higher on five tasks and 24 of 36 task–model pairs, its overall mean was 0.785 pp lower. On the 1,179-class fold classification task, the deficit was 19.975 pp. Full fine-tuning and LoRA also scored below ridge on this task, by 20.514 and 22.413 pp, respectively.

To assess the role of initialization, we compared `P3` with LP-FT using a ridge initialization that preserved the task’s readout structure. On nine tasks, this control scored 68.553%, giving `P3` a mean advantage of 2.605 pp (6/9 tasks, 26/36 pairs, LOO [1.295, 3.168]). The advantage was 13.078 pp for fold classification and averaged 1.295 pp across the other eight tasks. Using the alternative `B2` readouts on Tasks 02 and 08 raised the LP-FT mean to 71.760%, 0.602 pp above `P3`. The ranking therefore depended on which readout the control used.

Across the 18 primary tasks, `P3` at *T* +*H* averaged 69.457% versus 66.119% for structure-matched LP-FT (difference 3.338 pp, 13/18 tasks, LOO [2.755, 3.647]). Including Task 12 gave a difference of 3.438 pp (56/76 pairs), or 2.903 pp after excluding Task 08. On Task 15 the log error fell from 0.08968 to 0.08159. Counting each task in its own metric, `P3` led on 15 of 20 tasks and 59 of 80 task–model pairs (Table S17).

#### Patterns in the proposed updates

Auditing all 2,272 strict DSL proposals from `gpt-6.3-astra` (Supplementary Material, Appendix E) reveals three recurring motifs (Table 4): (i) **multi-scale ridge blending** on *H* with mean-calibration bias `cal`; (ii) **geometry-preserving column normalization** (`cnorm`) anchored to `W0` on cosine-geometry tasks (Task 08); and (iii) **RMS-scaled soft outlier damping** on attention *T* paired with small per-tensor Adam rates (median 1.5×10^−3^) in P3.

**Table 4.** Representative verbatim high-gain writes formulas authored by gpt-6.3-astra (*H* vs. *T* +*H*; ΔB0 in pp).

| Config (ΔB0) | Verbatim writes formula & motif |
|---|---|
| 09-ProtT5-P2 | H=0.7*ridge(4e-4)+0.3*ridge(4e-3), b=cal |
| (*H*, +21.24) | *Multi-scale closed-form ridge blend + bias cal.* |
| 08-650-P2 | H=0.30*W0 + 0.65*ridge(1.6e-3)/(cnorm+1e-8) |
| (*H*, +17.45) | *Geometry-preserving col. norm + ori-gin anchor* |
| 09-150-P3 | T=W0/sqrt(1+0.035*square(W0/rms)) |
| (*T*+*H*, +18.56) | H=0.03*W0 + 0.67*ridge(5e-4) + 0.3*ridge(3e-3) |
|  | *RMS soft damping on T + ridge init (lr ≤ 5e-4)* |

## 5. Limitations and audit results

1. **Public data**. We evaluated archived observations and a synthetic diagnostic task. Pretraining may have exposed the models to some public records. Grouping tasks into 15 source units tests sensitivity to shared sources but cannot establish that the records were unseen.
2. **Single seed, non-independent cells, and external controls**. All runs share seed 760 and reuse each task’s test items across its applicable masks, so W/T/L counts and resample intervals are descriptive summaries. On Task `19`, a no-PLM neighbor control scores 58.307% (vs. 61.270% origin, 65.854% P3).
3. **One LLM and a fixed training budget**. The results apply to `gpt-6.3-astra` and the tested step budget. A longer training schedule could change the ranking. On Tasks 07 and 13, the recomputed ridge initialization hashes differed from the archived `P0` hashes. Excluding both left a 2.668 pp advantage over structure-matched LP-FT on the remaining 17 percentage tasks, including Task 12 (Table S17).
4. **Logged compute and prompt footprint**. Controlled execution logged 8.72 GPU-h (31, 388 s, 100 jobs, median 158.9 s, 130,568 forwards, 1,156 denial probes; Tables S15 and S16) plus 8.90 GPU-h for the 9-task baselines; 2,272 LLM runs averaged 4,470 (R1) + 1,836 (R2) prompt chars and 355-char outputs. Matching step counts does not equalize total computation.
5. **Fold classification and baseline coverage**. Five of the 2,831 test items have labels outside the 1,179 classes predicted by the readout. Their maximum contribution to accuracy is about 0.18 pp. The location-selection experiments and full set of baselines cover nine tasks, so their rankings may differ on the remaining tasks.

## 6. Conclusion

For the four protein language models tested here, fitting the readout accounted for most of the mean gain over the initial model. On nine tasks, changing how the readout was updated had a larger effect than asking the LLM to choose a different edit location. The advantage over a fixed gradient protocol extended across all 18 primary tasks, but the ranking changed with the comparator. Frozen-feature ridge regression had the highest nine-task mean, driven by its performance on fold classification. Evaluations of model editing should therefore report the readout structure and include a fitted readout baseline alongside comparisons at matched parameter locations.

## Supporting information

Supplementary Material for PLM-EditBench

## Data and code availability

Supplementary Table S1 lists the data sources, split sizes and metrics. The source datasets remain subject to their respective terms of use. Tables S2–S17 report aggregate results and execution summaries. The authors currently have no plans to release the study code or item-level predictions publicly.

## Study scope and AI use

The study evaluated existing data and a synthetic diagnostic. It involved no sequence generation, variant optimization or wet-lab experiments. Isolated LLM sessions proposed parameter updates and selected edit locations in the experiments. The authors also used LLM assistance to organize reported statistics, prepare plotting scripts, edit the manuscript and check consistency between the text and supplementary tables.

## Footnotes

1 Hosted Codex/Responses API snapshot, December 2026, with medium reasoning effort and default sampling settings.

