## Supplementary Material for PLM-EditBench for "PLM-EditBench: Disentangling Where to Edit and How to Update in LLM-Guided Parameter Modification of Protein Language Models"


**Mutian Liu**[*] **Zhenghang Chen**[*]

Beijing University of Posts and Telecommunications, Beijing 102206, China

2025213565@bupt.cn 2024213414@bupt.cn

[*]These authors contributed equally.


### A. Complete 20-Task Specification, Provenance, and Split Sizes

Table S1 documents the provenance, data source, split sizes (origin-fitting, adaptation-fitting, development, and formal test panels), and evaluation metric for all 20 tasks in PLM-EditBench. The main text uses two-digit task identifiers throughout. In this supplement, tasks carrying the `B`-suffix denote newly constructed structural observation substitutes derived from public NetSurfP 2.0, CATH, and crystallographic $B$-factor archives (`07B`, `11B`, `13B`, `15B`, `16B`, `19B`, `20B`) or the cleaned synthetic sequence-composition diagnostic (`12B`). Specifically:

- `07B` **(Local SS label set):** Mean last-layer representation over the central 9 residues; 4-column readout $H$ predicting presence ($+1/-1$) of coil, strand, turn, and other secondary-structure classes; scored by exact 4-label set match.
- `11B` **(Fragment solvent exposure):** Mean representation over 33 residues; single-column $H$ predicting whether mean relative solvent accessibility exceeds the origin-set median; scored by balanced accuracy.
- `12B` **(Synthetic AA-type count ranking):** Pairwise ranking of 8-character amino-acid diversity re-run after purging cross-task summary statistics from the fitting packet.
- `13B` **(Rare $3_{10}$-helix detection):** Mean representation over central 5 residues; single-column $H$ detecting presence of Q8 class-`G` annotation with equal class total weights; scored by balanced accuracy.
- `15B` **(Bounded intra-chain spatial distance):** Mean representation of positions 8 and 26; continuous single-column $H$ predicting $\log_{10}$-clamped spatial distance (threshold fixed on origin set), scored by equal-weighted exact MAE (278 items) and one-sided lower-bound error (584 items; lower is better).
- `16B` **(Crystal $B$-factor comparison):** Left-minus-right representation difference at two target positions within a 144-residue chain; pairwise binary classification.
- `19B` **(Local bending with neighbor reference):** Left-minus-right representation difference predicting the residual angle-cosine difference relative to neighbor-reference means (added back at inference). An external no-PLM neighbor-reference control scores 58.307% (vs. 61.270% origin `B0` and 65.854% `P3`).
- `20B` **(Non-local packing comparison):** Left-minus-right representation difference predicting which of two positions has more intra-chain neighbors within 10 Å at sequence separation $\geq 12$.

### B. Module Regimes, Complete 15-Position Breakdown, and Rank Analysis

Table S2 details the module-regime gains over the shared origin `B0` (62.660%) and the paired marginal additions for $E, T, N, H$ across all four arms on the 18 primary non-synthetic percentage tasks. Table S3 reports the paired accuracy difference of strict LLM updates over traditional updates (`P2-P0` structure-matched and `P3-P1` forced-gradient) for every single one of the 15 non-empty target-position masks. Masks containing $N$ have $n=64$ (excluding Tasks 02 and 14); all other masks have $n=72$ with zero missing cells.

To complement Main Paper Figure 4b (`P3-P1`), Figure S1 presents the complete 15-mask $\times$ 19-task gradient-free heatmap (`P2-P0`), confirming that gradient-free LLM gains are concentrated almost exclusively on readout-including masks (+2.4 to +3.4 pp mask means) while remaining near zero on backbone-only masks (0.0 to +0.4 pp). Figure S2 disaggregates all 15 masks by PLM backbone, showing that under `P3-P1` smaller ESM-2 models (35M/150M) exhibit the largest readout-including advantage, whereas under `P2-P0` ESM-2 650M leads across readout-including masks. Figure S3 summarizes within-cell rank probabilities across all 1,016 primary cells:

*Table S1.* Complete specification of all 20 tasks in PLM-EditBench, including provenance, source archive, split counts (where explicitly re-partitioned for substitute/diagnostic tasks), and formal test panel sizes.

| ID | Task | Type | Source | Origin set | Fit | Dev | Formal | Metric |
|---|---|---|---|---:|---:|---:|---:|---:|
| `01` | Secondary-structure boundary | Biological | NetSurfP 2.0 | 192 | 512 | 192 | 1,200 | Accuracy |
| `02` | Intra-chain long-range contact | Biological | Archive | Archived† | 417 | 197 | 936 | Accuracy |
| `03` | Solvent-accessibility ranking | Biological | NetSurfP 2.0 | 160 | 1,286 | 531 | 1,250 | Accuracy |
| `04` | Intra-chain missing coordinates | Biological | Archive | 160 | 139 | 240 | 1,138 | Accuracy |
| `05` | Glycine backbone $\phi$ angle | Biological | Archive | 160 | 447 | 256 | 1,607 | Accuracy |
| `06` | GO binding keyword | Biological | UniProt/GO | Archived† | 2,469 | 280 | 800 | Accuracy |
| `07` | Local SS label set | Biological | NetSurfP 2.0 | 256 | 768 | 192 | 800 | Set accuracy |
| `08` | Fold classification (1,179 cls) | Biological | TAPE/SCOP | Archived† | 5,087 | 724 | 2,831 | Accuracy |
| `09` | Cytoplasmic annotation | Biological | DeepLoc/HPA | Archived† | 2,480 | 640 | 2,973 | Bal. accuracy |
| `10` | Cross-cell-line melting temp. | Biological | Meltome | Archived† | 368 | 254 | 1,484 | Accuracy |
| `11` | Fragment solvent exposure | Biological | NetSurfP 2.0 | 1,024 | 3,072 | 640 | 1,305 | Bal. accuracy |
| `12` | Amino-acid-type count ranking | Synth. diag. | Synthetic | 64 | 64 | 12 | 1,327 | Accuracy |
| `13` | Rare $3_{10}$-helix detection | Biological | NetSurfP 2.0 | 256 | 1,024 | 256 | 1,078 | Bal. accuracy |
| `14` | Known-protein novel PPI pair | Biological | HuRI | Archived† | 15,249 | 350 | 800 | Accuracy |
| `15` | Bounded intra-chain distance | Biological | CATH | 256 | 1,024 | 256 | 862 | Log-error ↓ |
| `16` | Crystal $B$-factor comparison | Biological | Crystal $B$-factor | 128 | 640 | 192 | 800 | Accuracy |
| `17` | Ligand-binding site (8-way) | Biological | P2Rank/COACH | 256 | 511 | 191 | 800 | Accuracy |
| `18` | Adjacent-Ser phosphosite loc. | Biological | PhosphoSite | 520 | 1,479 | 234 | 850 | Accuracy |
| `19` | Local bending (neighbor ref.) | Biological | CATH | 256 | 1,024 | 256 | 1,595 | Accuracy |
| `20` | Non-local packing comparison | Biological | CATH | 256 | 1,024 | 256 | 800 | Accuracy |

†Shared origin readout (`C0000`) loaded from frozen archived head; chain-level tasks (`01`–`05`) report chain counts (Fit obs.: 69k/68k/49k/2.8k/5.5k); `14` reports graph nodes / dev pairs.

`P3` ranks 1st in 56% of all cells (67% on backbone-only masks; mean rank 1.64), whereas on readout-including masks `P2` rises sharply to 2nd overall (mean rank 1.84) while traditional gradient `P1` drops to last (mean rank 3.37).

*Table S2.* Module-regime gains over shared origin `B0` (62.660%, top) and paired marginal module additions holding the other three bits fixed (bottom), in percentage points across the four arms on the 18 primary tasks.

| Scope / Contrast | `P0` | `P1` | `P2` | `P3` |
|---|---:|---:|---:|---:|
| Backbone only (no $H$) | −0.010 | +1.618 | +0.126 | +2.495 |
| $T$ only (`C0100`) | −0.001 | +2.397 | +0.010 | +3.354 |
| $H$ only (`C0001`) | +3.658 | +2.775 | +6.599 | +6.675 |
| $T$+$H$ (`C0101`) | +3.643 | +3.443 | +**6.822** | +6.797 |
| All joint (Body+$H$) | +3.666 | +3.262 | +6.485 | +6.662 |
| Add $E$ (544 edges) | +0.008 | +0.065 | −0.134 | −0.151 |
| Add $T$ (544 edges) | −0.002 | +1.406 | +0.018 | +1.058 |
| Add $N$ (16 tasks, 512 edges) | −0.008 | +0.258 | +0.177 | +0.595 |
| Add $H$ (544 edges) | +3.675 | +1.783 | +6.399 | +4.475 |

### C. Complete 20-Task Breakdown and 9-Task Core Baselines

Table S4 details the absolute means and paired contrasts across all **20 tasks** (the 18 primary percentage tasks, synthetic diagnostic `12B`, and continuous log-error task `15B`). Table S5 retains the absolute 9-task core equal-weighted accuracies of all 11 reference methods (`B0`–`B8`, `W0`, `W1`) across the four PLM backbones.

### D. Special-Metric, Sub-Panel, Item-Churn, and Generalization Diagnostics

**Task `15B` Continuous Log-Error Decomposition.** Table S11 decomposes `15B` into its 278 exact-distance items (MAE) and 584 lower-bounded items (one-sided underestimation penalty) across all four backbones. Relative to the shared origin `B0`, both `P2` and `P3` lower combined error on every backbone, with `P2` achieving especially sharp reductions on the lower-bound component (0.0509–0.0590 on ESM-2) and `P3` achieving the lowest exact MAE on all four backbones.

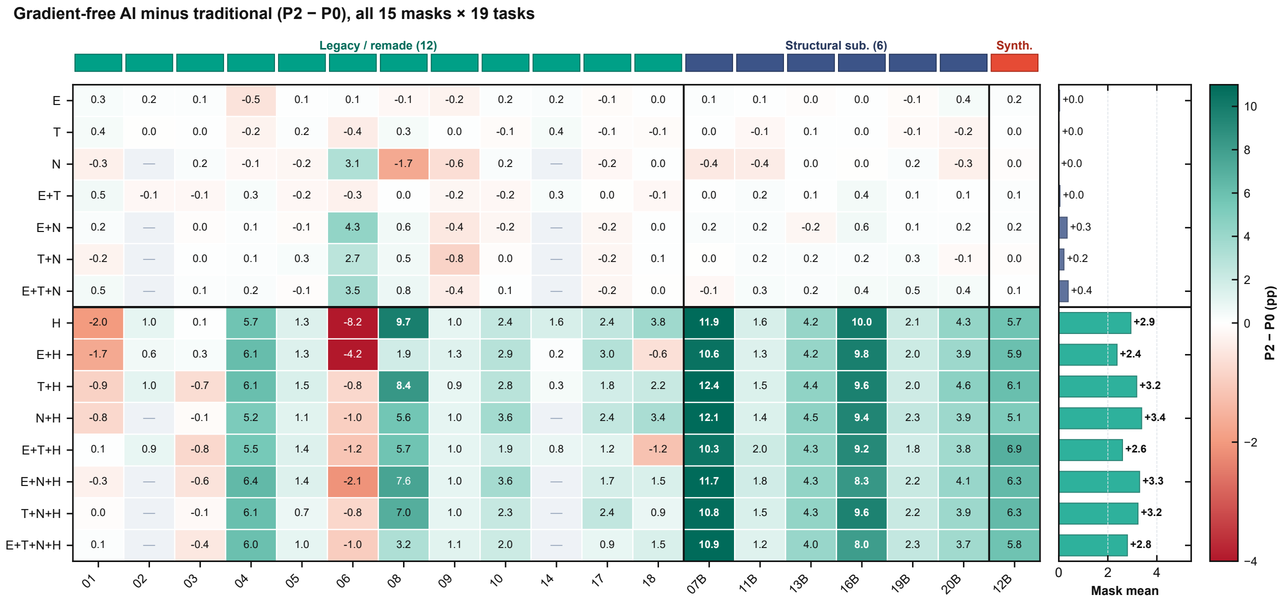


*Figure S1.* **Companion 15-mask × 19-task heatmap of gradient-free AI minus traditional updates (`P2`-`P0`, pp).** Grouped by readout-free vs. readout-including masks and task provenance, with right-side per-mask means over the 18 primary tasks. Dashes indicate structurally unreachable $N$-masks on Tasks 02 and 14.

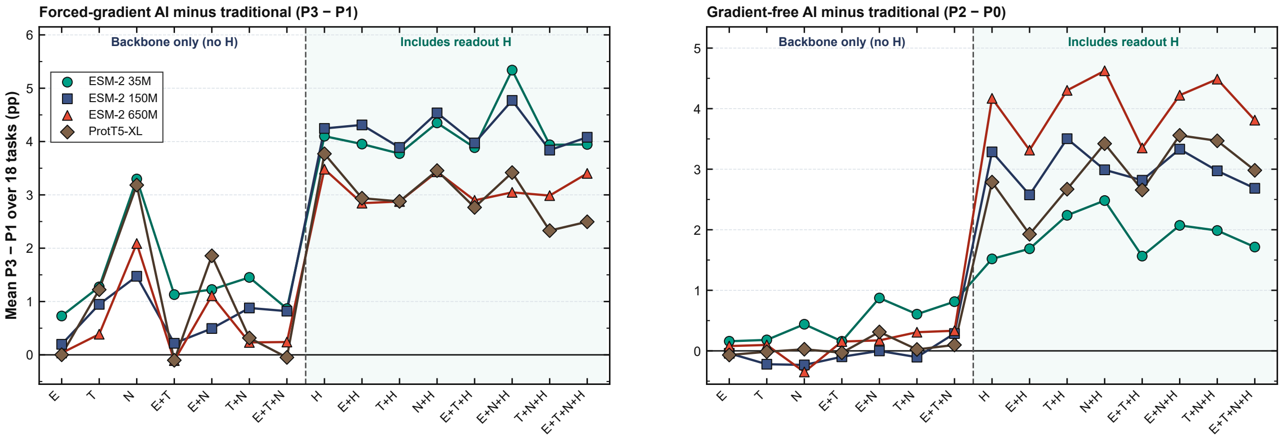


*Figure S2.* **Per-mask AI advantage disaggregated across the four PLM backbones (18 primary tasks).** Left: `P3`-`P1` (forced gradient). Right: `P2`-`P0` (gradient-free). Vertical dashed line separates backbone-only masks (left) from readout-including masks (right).

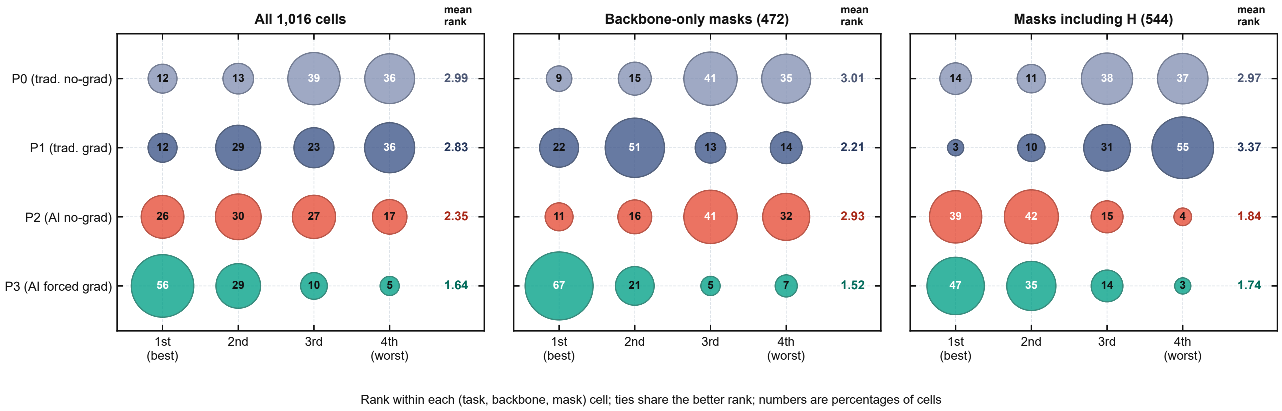


*Figure S3.* **Within-cell rank-probability bubble matrix across the 1,016 primary cells.** Bubble area and labels show the percentage of cells in which each arm achieves 1st–4th rank (ties share the better rank), alongside mean rank on the right.

*Table S3.* Per-position paired accuracy difference (pp) of strict AI minus traditional updates across all 15 valid masks on the 18 primary tasks ($n=72$ for $N$-free masks; $n=64$ for $N$-containing masks).

| Code | Modules | $n$ | `P2`−`P0` (pp) | `P2` W/T/L | `P3`−`P1` (pp) | `P3` W/T/L |
|---|---|---:|---:|---:|---:|---:|
| `C1000` | $E$ | 72 | +0.033 | 10/2/6 | +0.241 | 13/0/5 |
| `C0100` | $T$ | 72 | +0.011 | 9/0/9 | +0.958 | 17/0/1 |
| `C0010` | $N$ | 64 | −0.029 | 5/1/10 | +2.511 | 15/0/1 |
| `C0001` | $H$ | 72 | +2.940 | 16/0/2 | +3.900 | 15/1/2 |
| `C1100` | $E+T$ | 72 | +0.046 | 9/1/8 | +0.284 | 11/0/7 |
| `C1010` | $E+N$ | 64 | +0.340 | 9/1/6 | +1.171 | 14/0/2 |
| `C1001` | $E+H$ | 72 | +2.376 | 15/0/3 | +3.512 | 16/0/2 |
| `C0110` | $T+N$ | 64 | +0.208 | 10/0/6 | +0.720 | 14/0/2 |
| `C0101` | $T+H$ | 72 | +3.179 | 15/0/3 | +3.354 | 17/0/1 |
| `C0011` | $N+H$ | 64 | +3.380 | 13/0/3 | +3.944 | 15/1/0 |
| `C1110` | $E+T+N$ | 64 | +0.382 | 11/0/5 | +0.470 | 12/0/4 |
| `C1101` | $E+T+H$ | 72 | +2.597 | 15/0/3 | +3.380 | 18/0/0 |
| `C1011` | $E+N+H$ | 64 | +3.296 | 13/0/3 | +4.144 | 16/0/0 |
| `C0111` | $T+N+H$ | 64 | +3.229 | 13/0/3 | +3.274 | 15/1/0 |
| `C1111` | $E+T+N+H$ | 64 | +2.798 | 14/0/2 | +3.481 | 16/0/0 |

*Table S4.* Complete 20-task summary averaged equally over valid masks and backbones. Tasks `01`–`20B` (except `15B`) are in % / pp; `15B` is log-error (↓) with positive differences indicating error reduction.

| Task | Items | `B0` | `P0` | `P1` | `P2` | `P3` | `P2`−`P0` | `P3`−`P1` | `P3`−`P2` | DiD |
|---|---:|---:|---:|---:|---:|---:|---:|---:|---:|---:|
| 01 SS-Bnd | 1,200 | 60.58 | 61.90 | 61.86 | 61.63 | 61.90 | −0.269 | +0.040 | +0.275 | +0.310 |
| 02 Contact[†] | 936 | 76.68 | 76.79 | 77.92 | 77.29 | 78.69 | +0.500 | +0.775 | +1.404 | +0.275 |
| 03 SASA | 1,250 | 67.12 | 69.63 | 67.67 | 69.51 | 69.59 | −0.127 | +1.921 | +0.079 | +2.048 |
| 04 Missing | 1,138 | 69.09 | 67.92 | 71.10 | 71.04 | 72.57 | +3.124 | +1.478 | +1.532 | −1.646 |
| 05 Gly-$\phi$ | 1,607 | 72.45 | 75.11 | 76.23 | 75.77 | 77.67 | +0.660 | +1.448 | +1.908 | +0.788 |
| 06 GO-Bind | 800 | 68.38 | 76.90 | 77.25 | 76.49 | 79.14 | −0.402 | +1.892 | +2.648 | +2.294 |
| 07B SS-Set | 800 | 32.44 | 31.61 | 35.33 | 37.64 | 39.26 | +6.035 | +3.925 | +1.615 | −2.110 |
| 08 Fold | 2,831 | 36.89 | 37.79 | 39.95 | 41.09 | 42.96 | +3.307 | +3.010 | +1.869 | −0.298 |
| 09 Cyto | 2,973 | 52.08 | 61.87 | 64.65 | 62.24 | 67.69 | +0.372 | +3.038 | +5.452 | +2.666 |
| 10 $T_m$ | 1,484 | 70.55 | 69.44 | 70.31 | 70.87 | 71.55 | +1.433 | +1.238 | +0.676 | −0.195 |
| 11B Exposure | 1,305 | 65.08 | 65.14 | 65.14 | 65.99 | 66.17 | +0.854 | +1.033 | +0.178 | +0.178 |
| 13B $3_{10}$-Helix | 1,078 | 50.70 | 52.91 | 53.86 | 55.23 | 56.73 | +2.317 | +2.876 | +1.505 | +0.558 |
| 14 PPI[†] | 800 | 67.09 | 67.65 | 67.15 | 68.19 | 67.65 | +0.540 | +0.500 | −0.540 | −0.040 |
| 16B B-Factor | 800 | 73.72 | 74.02 | 75.98 | 79.06 | 80.78 | +5.033 | +4.804 | +1.727 | −0.229 |
| 17 Ligand-8 | 800 | 70.44 | 72.82 | 71.17 | 73.81 | 73.21 | +0.988 | +2.044 | −0.598 | +1.056 |
| 18 Phospho | 850 | 74.79 | 77.17 | 75.21 | 77.91 | 78.08 | +0.741 | +2.869 | +0.175 | +2.127 |
| 19B Bending | 1,595 | 61.27 | 63.84 | 62.54 | 65.04 | 65.85 | +1.206 | +3.310 | +0.810 | +2.104 |
| 20B Packing | 800 | 58.53 | 60.53 | 58.89 | 62.70 | 63.16 | +2.171 | +4.263 | +0.460 | +2.092 |
| **18-Task Primary** | **23,047** | **62.66** | **64.61** | **65.12** | **66.19** | **67.37** | **+1.582** | **+2.248** | **+1.176** | **+0.665** |
| 12B Synth. AA | 1,327 | 72.53 | 71.00 | 74.51 | 74.24 | 74.79 | +3.234 | +0.276 | +0.550 | −2.958 |
| **19-Task Pct.** | **24,374** | **63.18** | **64.95** | **65.62** | **66.62** | **67.76** | **+1.669** | **+2.144** | **+1.143** | **+0.475** |
| 15B Dist. (↓) | 862 | 0.0980 | 0.0925 | 0.0909 | 0.0872 | 0.0871 | +0.0053 | +0.0038 | +0.0001 | −0.0015 |

*Table S5.* Absolute 9-task equal-weighted accuracy (%) of standard baselines (`B0`–`B8`) and historical autonomous LLM arms (`W0`, `W1`) across the four PLM backbones, alongside strict fixed-position AI (`P2`/`P3` at $T{+}H$).

| Method | ESM-2 35M | ESM-2 150M | ESM-2 650M | ProtT5 | 9-Task Mean | vs. `B2` (pp) |
|---|---:|---:|---:|---:|---:|---:|
| `B0` Shared Origin | 56.102 | 64.003 | 66.942 | 67.984 | 63.758 | −8.185 |
| `B1` Linear Probe | 64.814 | 70.350 | 72.772 | 73.490 | 70.357 | −1.586 |
| `B2` Ridge Regression | 66.137 | 72.071 | 74.491 | 75.071 | **71.943** | 0.000 |
| `B3` Single-Layer MLP | 57.251 | 59.912 | 61.404 | 61.886 | 60.113 | −11.830 |
| `B4` Partial FT (`P1` $T{+}H$) | 63.264 | 68.444 | 70.652 | 72.506 | 68.717 | −3.226 |
| `B5` LoRA (rank 8, 32 steps) | 63.683 | 68.846 | 71.942 | 73.402 | 69.468 | −2.474 |
| `B6` Full Fine-Tuning (32 steps) | 64.907 | 69.836 | 72.685 | 75.048 | 70.619 | −1.324 |
| `B7` Trad. Grad-Free Edit | 56.139 | 64.003 | 66.975 | 68.008 | 63.781 | −8.161 |
| `B8` Task-Specific Control | 62.325 | 65.584 | 67.169 | 69.315 | 66.098 | −5.845 |
| `W0` Autonomous AI (No-Grad) | 64.763 | 70.705 | 72.743 | 72.456 | 70.167 | −1.776 |
| `W1` Autonomous AI (Grad-Perm.) | 66.734 | 70.690 | 73.527 | 74.178 | 71.282 | −0.660 |
| `P2` Strict AI ($T{+}H$, No-Grad) | 64.950 | 70.834 | 72.957 | 73.991 | 70.683 | −1.260 |
| `P3` Strict AI ($T{+}H$, Forced-Grad) | 65.874 | 70.848 | 72.940 | 74.969 | 71.158 | −0.785 |

*Table S6.* Per-task × per-backbone paired differences for `P3−P1` (forced gradient) and `P2−P0` (gradient-free), averaged over valid masks within each (task, backbone) cell (pp; †`15B` reports log-error reduction).

| Task | `P3−P1` (forced gradient) | | | | | `P2−P0` (no gradient) | | | | |
|---|---|---|---|---|---|---|---|---|---|---|
| | 35M | 150M | 650M | ProtT5 | Mean | 35M | 150M | 650M | ProtT5 | Mean |
| `01` | +0.08 | +0.22 | −0.11 | −0.03 | **+0.04** | −0.66 | +0.33 | −0.28 | −0.47 | **−0.27** |
| `02` | +2.24 | +0.58 | +0.17 | +0.11 | **+0.77** | −1.40 | +2.00 | +1.71 | −0.31 | **+0.50** |
| `03` | +3.03 | +1.05 | +2.23 | +1.37 | **+1.92** | +0.48 | −0.53 | −0.18 | −0.27 | **−0.13** |
| `04` | +3.34 | +1.59 | +0.59 | +0.39 | **+1.48** | +1.49 | +3.60 | +3.88 | +3.53 | **+3.12** |
| `05` | +3.12 | +1.58 | +0.31 | +0.78 | **+1.45** | +0.49 | +0.44 | +1.32 | +0.40 | **+0.66** |
| `06` | +1.66 | +2.97 | +0.77 | +2.17 | **+1.89** | +1.26 | −1.21 | −0.37 | −1.29 | **−0.40** |
| `07B` | +4.48 | +3.08 | +3.98 | +4.16 | **+3.93** | +3.92 | +4.55 | +9.32 | +6.36 | **+6.04** |
| `08` | +2.96 | +3.15 | +4.61 | +1.33 | **+3.01** | +2.20 | +4.09 | +3.76 | +3.18 | **+3.31** |
| `09` | +2.72 | +1.96 | +3.33 | +4.15 | **+3.04** | +0.48 | +0.22 | +0.72 | +0.06 | **+0.37** |
| `10` | +1.59 | +0.95 | +1.32 | +1.10 | **+1.24** | +2.74 | +0.80 | +0.84 | +1.36 | **+1.43** |
| `11B` | +0.08 | +0.63 | +0.28 | +3.14 | **+1.03** | +0.31 | +0.37 | +1.71 | +1.03 | **+0.85** |
| `13B` | +3.77 | +4.87 | +2.51 | +0.36 | **+2.88** | +1.97 | +2.79 | +3.05 | +1.46 | **+2.32** |
| `14` | −0.30 | +1.77 | +0.14 | +0.39 | **+0.50** | +2.48 | −0.21 | +0.16 | −0.27 | **+0.54** |
| `16B` | +7.13 | +6.36 | +1.42 | +4.31 | **+4.80** | +4.00 | +6.17 | +4.41 | +5.55 | **+5.03** |
| `17` | +1.42 | +1.74 | +3.09 | +1.92 | **+2.04** | +0.72 | +0.80 | +1.57 | +0.86 | **+0.99** |
| `18` | +4.06 | +2.89 | +2.03 | +2.49 | **+2.87** | +0.02 | +0.61 | +1.60 | +0.73 | **+0.74** |
| `19B` | +3.17 | +4.67 | +2.53 | +2.86 | **+3.31** | −0.48 | +1.84 | +2.07 | +1.39 | **+1.21** |
| `20B` | +5.13 | +4.83 | +3.50 | +3.59 | **+4.26** | +1.29 | +1.20 | +3.06 | +3.13 | **+2.17** |
| *18-task mean* | +2.76 | +2.49 | +1.82 | +1.92 | **+2.25** | +1.18 | +1.55 | +2.13 | +1.47 | **+1.58** |
| *19-task mean (+12B)* | +2.65 | +2.39 | +1.71 | +1.83 | **+2.14** | +1.28 | +1.57 | +2.14 | +1.69 | **+1.67** |
| `12B` | +0.71 | +0.47 | −0.19 | +0.12 | +0.28 | +3.02 | +1.97 | +2.29 | +5.66 | +3.23 |
| `15B`† | +0.0046 | +0.0031 | +0.0026 | +0.0050 | +0.0038 | +0.0068 | +0.0083 | +0.0087 | −0.0026 | +0.0053 |

*Table S7.* Per-task × per-backbone gradient gaps for AI (`P3−P2`) and traditional (`P1−P0`) updates (pp; †`15B` reports log-error reduction).

| Task | `P3−P2` (AI gradient gap) | | | | | `P1−P0` (traditional gradient gap) | | | | |
|---|---|---|---|---|---|---|---|---|---|---|
| | 35M | 150M | 650M | ProtT5 | Mean | 35M | 150M | 650M | ProtT5 | Mean |
| `01` | +0.44 | +0.22 | −0.01 | +0.44 | **+0.28** | −0.29 | +0.33 | −0.18 | +0.01 | **−0.03** |
| `02` | +2.44 | +0.75 | +0.47 | +1.95 | **+1.40** | −1.21 | +2.17 | +2.01 | +1.54 | **+1.13** |
| `03` | +0.67 | −0.20 | +0.32 | −0.47 | **+0.08** | −1.89 | −1.78 | −2.10 | −2.12 | **−1.97** |
| `04` | +2.69 | +1.41 | +1.05 | +0.97 | **+1.53** | +0.85 | +3.42 | +4.34 | +4.11 | **+3.18** |
| `05` | +5.37 | +0.73 | +0.96 | +0.57 | **+1.91** | +2.73 | −0.41 | +1.97 | +0.18 | **+1.12** |
| `06` | +4.09 | +3.90 | +1.46 | +1.14 | **+2.65** | +3.69 | −0.28 | +0.33 | −2.32 | **+0.35** |
| `07B` | +1.50 | +1.80 | +1.33 | +1.82 | **+1.61** | +0.93 | +3.28 | +6.67 | +4.03 | **+3.73** |
| `08` | +2.33 | +0.56 | +2.19 | +2.39 | **+1.87** | +1.58 | +1.50 | +1.34 | +4.25 | **+2.17** |
| `09` | +5.89 | +5.12 | +5.15 | +5.64 | **+5.45** | +3.66 | +3.38 | +2.55 | +1.55 | **+2.79** |
| `10` | +0.84 | +0.49 | +0.17 | +1.21 | **+0.68** | +1.99 | +0.33 | −0.32 | +1.48 | **+0.87** |
| `11B` | −0.25 | +0.40 | −0.12 | +0.69 | **+0.18** | −0.02 | +0.14 | +1.31 | −1.43 | **−0.00** |
| `13B` | +1.02 | −0.80 | +2.04 | +3.76 | **+1.50** | −0.78 | −2.88 | +2.58 | +4.86 | **+0.95** |
| `14` | −1.82 | +0.38 | +0.07 | −0.79 | **−0.54** | +0.96 | −1.61 | +0.09 | −1.45 | **−0.50** |
| `16B` | +2.72 | +2.25 | +0.70 | +1.23 | **+1.73** | −0.41 | +2.07 | +3.69 | +2.47 | **+1.96** |
| `17` | −0.09 | −0.65 | −1.20 | −0.45 | **−0.60** | −0.80 | −1.59 | −2.72 | −1.51 | **−1.65** |
| `18` | +0.52 | +0.18 | −0.38 | +0.38 | **+0.17** | −3.52 | −2.10 | −0.81 | −1.38 | **−1.95** |
| `19B` | +1.01 | +0.84 | +0.50 | +0.89 | **+0.81** | −2.65 | −1.99 | +0.04 | −0.59 | **−1.29** |
| `20B` | +0.68 | +0.43 | −0.52 | +1.26 | **+0.46** | −3.17 | −3.19 | −0.97 | +0.80 | **−1.63** |
| *18-task mean* | +1.67 | +0.99 | +0.79 | +1.26 | **+1.18** | +0.09 | +0.04 | +1.10 | +0.80 | **+0.51** |
| *19-task mean (+12B)* | +1.64 | +0.94 | +0.79 | +1.21 | **+1.14** | +0.27 | +0.12 | +1.21 | +1.07 | **+0.67** |
| `12B` | +1.09 | +0.07 | +0.73 | +0.31 | +0.55 | +3.40 | +1.57 | +3.21 | +5.85 | +3.51 |
| `15B`† | −0.0017 | −0.0021 | +0.0020 | +0.0023 | +0.0001 | +0.0005 | +0.0030 | +0.0082 | −0.0053 | +0.0016 |

*Table S8.* Absolute per-task scores across ESM-2 35M and ESM-2 150M averaged over valid masks (%; `15B` in raw log-error ↓).

| Task | ESM-2 35M | | | | | ESM-2 150M | | | | |
|---|---|---|---|---|---|---|---|---|---|---|
| | B0 | P0 | P1 | P2 | P3 | B0 | P0 | P1 | P2 | P3 |
| 01 | 40.67 | 44.96 | 44.66 | 44.30 | 44.74 | 64.33 | 63.83 | 64.16 | 64.16 | 64.38 |
| 02 | 61.65 | 65.02 | 63.81 | 63.61 | 66.06 | 78.85 | 76.92 | 79.09 | 78.92 | 79.67 |
| 03 | 58.40 | 60.64 | 58.75 | 61.12 | 61.79 | 67.44 | 69.66 | 67.89 | 69.13 | 68.93 |
| 04 | 60.54 | 62.41 | 63.26 | 63.90 | 66.60 | 70.04 | 68.66 | 72.08 | 72.26 | 73.67 |
| 05 | 58.87 | 66.47 | 69.21 | 66.96 | 72.33 | 75.23 | 77.19 | 76.78 | 77.63 | 78.37 |
| 06 | 64.88 | 74.43 | 78.12 | 75.69 | 79.78 | 65.38 | 75.32 | 75.04 | 74.11 | 78.01 |
| 07B | 32.62 | 34.20 | 35.13 | 38.12 | 39.62 | 35.50 | 34.00 | 37.27 | 38.55 | 40.35 |
| 08 | 39.88 | 40.91 | 42.49 | 43.11 | 45.44 | 32.21 | 33.78 | 35.28 | 37.87 | 38.43 |
| 09 | 51.77 | 61.55 | 65.21 | 62.03 | 67.92 | 52.87 | 62.42 | 65.80 | 62.64 | 67.76 |
| 10 | 68.26 | 65.39 | 67.39 | 68.13 | 68.97 | 69.68 | 69.05 | 69.38 | 69.85 | 70.33 |
| 11B | 65.25 | 64.97 | 64.95 | 65.28 | 65.04 | 65.83 | 65.70 | 65.85 | 66.07 | 66.47 |
| 12B | 72.04 | 72.01 | 75.41 | 75.03 | 76.12 | 71.74 | 70.86 | 72.43 | 72.84 | 72.91 |
| 13B | 48.09 | 51.58 | 50.80 | 53.54 | 54.57 | 52.65 | 54.46 | 51.58 | 57.25 | 56.45 |
| 14 | 62.00 | 62.11 | 63.07 | 64.59 | 62.77 | 64.75 | 66.02 | 64.41 | 65.80 | 66.18 |
| 15B | 0.0981 | 0.0926 | 0.0921 | 0.0858 | 0.0875 | 0.0872 | 0.0872 | 0.0842 | 0.0790 | 0.0811 |
| 16B | 67.25 | 70.31 | 69.90 | 74.31 | 77.03 | 70.50 | 71.65 | 73.72 | 77.83 | 80.08 |
| 17 | 67.12 | 68.49 | 67.69 | 69.21 | 69.12 | 69.88 | 72.53 | 70.94 | 73.33 | 72.68 |
| 18 | 72.82 | 76.97 | 73.45 | 77.00 | 77.51 | 74.59 | 76.82 | 74.71 | 77.43 | 77.61 |
| 19B | 61.19 | 65.17 | 62.52 | 64.69 | 65.69 | 58.18 | 61.69 | 59.71 | 63.54 | 64.38 |
| 20B | 57.13 | 60.32 | 57.16 | 61.62 | 62.29 | 57.13 | 59.84 | 56.65 | 61.04 | 61.48 |

*Table S9.* Absolute per-task scores across ESM-2 650M and ProtT5-XL averaged over valid masks (%; `15B` in raw log-error ↓).

| Task | ESM-2 650M | | | | | ProtT5-XL | | | | |
|---|---|---|---|---|---|---|---|---|---|---|
| | B0 | P0 | P1 | P2 | P3 | B0 | P0 | P1 | P2 | P3 |
| 01 | 66.17 | 67.21 | 67.03 | 66.92 | 66.92 | 71.17 | 71.60 | 71.61 | 71.13 | 71.57 |
| 02 | 83.87 | 82.72 | 84.74 | 84.43 | 84.91 | 82.37 | 82.49 | 84.04 | 82.19 | 84.14 |
| 03 | 69.76 | 72.61 | 70.51 | 72.43 | 72.75 | 72.88 | 75.63 | 73.51 | 75.35 | 74.88 |
| 04 | 72.76 | 70.43 | 74.77 | 74.31 | 75.36 | 73.02 | 70.17 | 74.28 | 73.70 | 74.66 |
| 05 | 79.03 | 78.75 | 80.72 | 80.07 | 81.03 | 76.66 | 78.01 | 78.19 | 78.41 | 78.98 |
| 06 | 73.50 | 79.59 | 79.92 | 79.22 | 80.68 | 69.75 | 78.24 | 75.92 | 76.95 | 78.09 |
| 07B | 32.37 | 29.56 | 36.23 | 38.88 | 40.21 | 29.25 | 28.67 | 32.70 | 35.03 | 36.86 |
| 08 | 33.38 | 34.77 | 36.12 | 38.53 | 40.73 | 42.07 | 41.68 | 45.93 | 44.86 | 47.25 |
| 09 | 53.33 | 62.11 | 64.66 | 62.83 | 67.99 | 50.35 | 61.39 | 62.95 | 61.45 | 67.10 |
| 10 | 70.69 | 70.34 | 70.02 | 71.17 | 71.34 | 73.58 | 72.99 | 74.47 | 74.35 | 75.56 |
| 11B | 67.32 | 65.53 | 66.83 | 67.24 | 67.11 | 61.90 | 64.34 | 62.92 | 65.37 | 66.06 |
| 12B | 72.49 | 71.42 | 74.63 | 73.71 | 74.44 | 73.85 | 69.72 | 75.57 | 75.38 | 75.68 |
| 13B | 51.83 | 52.64 | 55.22 | 55.69 | 57.73 | 50.23 | 52.97 | 57.83 | 54.43 | 58.19 |
| 14 | 71.75 | 71.62 | 71.71 | 71.79 | 71.86 | 69.87 | 70.84 | 69.39 | 70.57 | 69.79 |
| 15B | 0.0889 | 0.0913 | 0.0831 | 0.0826 | 0.0805 | 0.1178 | 0.0989 | 0.1041 | 0.1015 | 0.0991 |
| 16B | 81.62 | 78.83 | 82.53 | 83.24 | 83.94 | 75.50 | 75.30 | 77.77 | 80.85 | 82.08 |
| 17 | 69.75 | 72.79 | 70.08 | 74.37 | 73.17 | 75.00 | 77.47 | 75.96 | 78.33 | 77.88 |
| 18 | 74.24 | 75.58 | 74.77 | 77.18 | 76.80 | 77.53 | 79.30 | 77.92 | 80.03 | 80.41 |
| 19B | 63.82 | 64.25 | 64.29 | 66.32 | 66.83 | 61.88 | 64.24 | 63.65 | 65.63 | 66.52 |
| 20B | 58.63 | 59.98 | 59.01 | 63.03 | 62.51 | 61.25 | 61.96 | 62.76 | 65.09 | 66.35 |

*Table S10.* Cell-level win/tie/loss counts per task across all 20 tasks (each cell is one (backbone, mask) pair; $n=28$ for $N$-bypassing Tasks 02 and 14, $n=60$ for all others).

| Task | $n$ | P2−P0 | | | P3−P1 | | | P3−P2 | | |
|---|---|---|---|---|---|---|---|---|---|---|
| | | W | T | L | W | T | L | W | T | L |
| 01 | 60 | 25 | 4 | 31 | 33 | 5 | 22 | 37 | 3 | 20 |
| 02 | 28 | 12 | 0 | 16 | 19 | 3 | 6 | 25 | 1 | 2 |
| 03 | 60 | 25 | 6 | 29 | 53 | 1 | 6 | 34 | 3 | 23 |
| 04 | 60 | 44 | 3 | 13 | 51 | 1 | 8 | 46 | 2 | 12 |
| 05 | 60 | 44 | 5 | 11 | 52 | 2 | 6 | 52 | 2 | 6 |
| 06 | 60 | 24 | 2 | 34 | 45 | 2 | 13 | 39 | 0 | 21 |
| 07B | 60 | 41 | 4 | 15 | 52 | 0 | 8 | 45 | 2 | 13 |
| 08 | 60 | 47 | 1 | 12 | 50 | 4 | 6 | 47 | 0 | 13 |
| 09 | 60 | 40 | 0 | 20 | 57 | 0 | 3 | 35 | 0 | 25 |
| 10 | 60 | 43 | 6 | 11 | 49 | 1 | 10 | 42 | 0 | 18 |
| 11B | 60 | 45 | 0 | 15 | 42 | 0 | 18 | 34 | 0 | 26 |
| 12B | 60 | 42 | 5 | 13 | 35 | 1 | 24 | 34 | 0 | 26 |
| 13B | 60 | 48 | 0 | 12 | 41 | 0 | 19 | 37 | 0 | 23 |
| 14 | 28 | 18 | 2 | 8 | 18 | 3 | 7 | 10 | 1 | 17 |
| 15B | 60 | 46 | 0 | 14 | 41 | 0 | 19 | 29 | 0 | 31 |
| 16B | 60 | 47 | 9 | 4 | 57 | 0 | 3 | 51 | 1 | 8 |
| 17 | 60 | 33 | 10 | 17 | 51 | 5 | 4 | 30 | 2 | 28 |
| 18 | 60 | 29 | 10 | 21 | 50 | 3 | 7 | 33 | 4 | 23 |
| 19B | 60 | 41 | 2 | 17 | 53 | 1 | 6 | 47 | 1 | 12 |
| 20B | 60 | 48 | 0 | 12 | 55 | 1 | 4 | 32 | 5 | 23 |
| **Primary 18 tasks (total)** | 1,016 | 654 | 64 | 298 | 828 | 32 | 156 | 676 | 27 | 313 |

*Table S11.* Task `15B` error decomposition across the 278 exact-value items, 584 lower-bound items, and their equal-weighted combined log-error (↓).

| Arm | ESM-2 35M | | | ESM-2 150M | | | ESM-2 650M | | | ProtT5-XL | | |
|---|---|---|---|---|---|---|---|---|---|---|---|---|
| | Exact | Bound | Comb. | Exact | Bound | Comb. | Exact | Bound | Comb. | Exact | Bound | Comb. |
| B0 | 0.1227 | 0.0734 | **0.0981** | 0.1068 | 0.0675 | **0.0872** | 0.1089 | 0.0690 | **0.0889** | 0.1346 | 0.1011 | **0.1178** |
| P0 | 0.1189 | 0.0662 | **0.0926** | 0.1114 | 0.0630 | **0.0872** | 0.1161 | 0.0665 | **0.0913** | 0.1337 | 0.0640 | **0.0989** |
| P1 | 0.1223 | 0.0619 | **0.0921** | 0.1045 | 0.0638 | **0.0842** | 0.1040 | 0.0622 | **0.0831** | 0.1314 | 0.0769 | **0.1041** |
| P2 | 0.1206 | 0.0509 | **0.0858** | 0.1059 | 0.0520 | **0.0790** | 0.1062 | 0.0590 | **0.0826** | 0.1270 | 0.0759 | **0.1015** |
| P3 | 0.1169 | 0.0581 | **0.0875** | 0.1012 | 0.0610 | **0.0811** | 0.1020 | 0.0591 | **0.0805** | 0.1235 | 0.0748 | **0.0991** |

**Task `09` Sub-Panel Breakdown (`09S` Swiss-Prot vs. `09H` HPA).** Table S12 reports negative-class recall, positive-class recall, and balanced accuracy separately for Swiss-Prot (`09S`, $n=1,483$) and Human Protein Atlas (`09H`, $n=1,490$). At the shared origin `B0`, predictions are heavily skewed toward the positive class (86.8%–89.2% positive recall vs. 14.4%–17.9% negative recall). Forced-gradient AI (`P3`) lifts negative-class recall to 63.4% on `09S` and 43.9% on `09H` while preserving 89.0% positive recall on `09S`, producing the highest balanced accuracy on both sub-panels (76.19% and 59.19%; combined 67.69%).

*Table S12.* Task `09` sub-panel breakdown across Swiss-Prot (`09S`) and HPA (`09H`), averaged equally over all 4 backbones and 15 non-origin masks (%).

| Arm | `09S` (Swiss-Prot, $n$=1,483) | | | `09H` (HPA, $n$=1,490) | | | Equal-weight mean | | |
|---|---|---|---|---|---|---|---|---|---|
| | Neg. rec. | Pos. rec. | Bal. acc. | Neg. rec. | Pos. rec. | Bal. acc. | Neg. rec. | Pos. rec. | Bal. acc. |
| `B0` | 17.9 | 86.8 | 52.36 | 14.4 | 89.2 | 51.80 | 16.1 | 88.0 | **52.08** |
| `P0` | 47.1 | 88.0 | 67.53 | 32.6 | 79.8 | 56.21 | 39.8 | 83.9 | **61.87** |
| `P1` | 57.2 | 85.1 | 71.17 | 41.6 | 74.7 | 58.14 | 49.4 | 79.9 | **64.65** |
| `P2` | 49.0 | 86.9 | 67.92 | 34.4 | 78.7 | 56.56 | 41.7 | 82.8 | **62.24** |
| `P3` | 63.4 | 89.0 | 76.19 | 43.9 | 74.5 | 59.19 | 53.6 | 81.7 | **67.69** |

**Joint Masks vs. Readout-Only (`C0001`) Item Churn.** To understand why expanding from readout-only $H$ (`C0001`) to joint backbone+$H$ masks yields small net gains under `P2` and `P3`, Table S13 and Figure S4 quantify exact item-level corrections versus broken items relative to `C0001`. Under `P3`, adding $T$ (`C0101`) corrects an average of 40.1 items while breaking 31.7 items (net +0.12 pp), whereas adding $E$ (`C1001`) breaks more items than it corrects (35.5 broken vs. 31.2 corrected, −0.37 pp). Traditional `P1` exhibits larger net gains from joint masks (+0.67 to +0.90 pp) primarily because its readout-only baseline `C0001` is much weaker (+2.775 pp over `B0` vs. +6.675 pp for `P3`).

*Table S13.* Item-level churn of the 7 joint (backbone+$H$) masks relative to readout-only `C0001` across the 18 primary tasks: mean primary-metric gain (pp), mean items corrected, and mean items broken per (task, backbone) cell.

| Joint mask | Mean gain vs. `C0001` (pp) | | | | Mean items corrected | | | | Mean items harmed | | | |
|---|---|---|---|---|---|---|---|---|---|---|---|---|
| | P0 | P1 | P2 | P3 | P0 | P1 | P2 | P3 | P0 | P1 | P2 | P3 |
| `C1001` (E+H) | +0.02 | +0.02 | −0.55 | −0.37 | 1.9 | 2.9 | 33.7 | 31.2 | 1.9 | 2.7 | 45.3 | 35.5 |
| `C0101` (T+H) | −0.02 | +0.67 | +0.22 | +0.12 | 0.4 | 33.6 | 35.8 | 40.1 | 0.6 | 20.0 | 35.2 | 31.7 |
| `C0011` (N+H) | +0.00 | +0.15 | +0.23 | −0.30 | 0.3 | 7.2 | 31.5 | 29.3 | 0.3 | 5.4 | 36.1 | 33.5 |
| `C1101` (E+T+H) | +0.02 | +0.69 | −0.32 | +0.17 | 2.2 | 34.6 | 33.3 | 37.5 | 2.1 | 20.5 | 39.4 | 34.1 |
| `C1011` (E+N+H) | +0.02 | +0.19 | +0.17 | −0.07 | 2.3 | 8.7 | 38.6 | 37.9 | 2.3 | 6.5 | 36.6 | 34.3 |
| `C0111` (T+N+H) | −0.01 | +0.84 | +0.07 | −0.29 | 0.6 | 40.4 | 33.4 | 32.8 | 0.7 | 22.2 | 38.8 | 38.1 |
| `C1111` (E+T+N+H) | +0.02 | +0.90 | −0.33 | −0.02 | 2.4 | 41.7 | 39.1 | 39.4 | 2.4 | 22.6 | 47.5 | 36.8 |

**Development-to-Formal Generalization.** Figure S5 compares development-set gain over origin against formal-panel gain over origin across all 4,064 primary-task arm runs. Both AI arms exhibit strong monotonic transfer from development to formal panels (global Spearman $\rho=0.73$ for both `P2` and `P3`; mean within-(task, backbone) $\rho=0.66$ for `P2` and 0.72 for `P3`), substantially exceeding traditional updates (`P0` $\rho=0.49$, within-cell 0.34; `P1` $\rho=0.48$, within-cell 0.42).

### E. Anatomy of 2,272 Strict LLM Proposals and Prompt Protocol

All 2,272 strict isolated AI proposals (1,136 `P2` + 1,136 `P3`) parse cleanly as structured JSON records with zero malformed outputs (2,271 confirmed automatically; 1 recorded with a numerical-pass auto-review objection on `11B-35M-P3-C0001`). Each proposal specifies explicit tensor-write formulas (`writes`, averaging 2.25 writes per `P2` run and 2.26 per `P3` run), per-tensor relative norm caps (`limits`: median 0.08 for backbone tensors, 0.75 / 0.40 for head $H$ under `P2`/`P3`, and 0.10 for bias), execution order, and—under `P3`—per-tensor Adam learning rates ($2,570$ total Adam targets; median rate $1.5 \times 10^{-3}$, range $[1.5 \times 10^{-5}, 4.0 \times 10^{-2}]$).

Figure S6 summarizes the empirical distribution of LLM-chosen learning rates by tensor type and the usage frequency of the top 16 formula primitives. Across both `P2` and `P3`, the LLM heavily relies on scale-normalizing

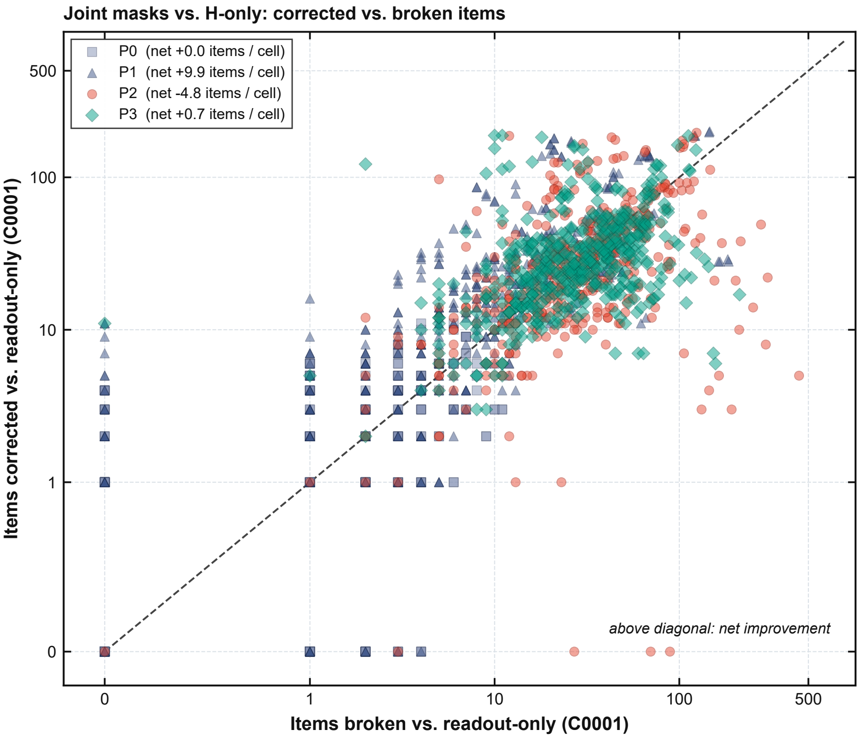


*Figure S4.* **Item-level churn of joint masks relative to readout-only `C0001` (18 primary tasks, symlog axes).** Points above the diagonal indicate more items corrected than broken relative to editing $H$ alone.

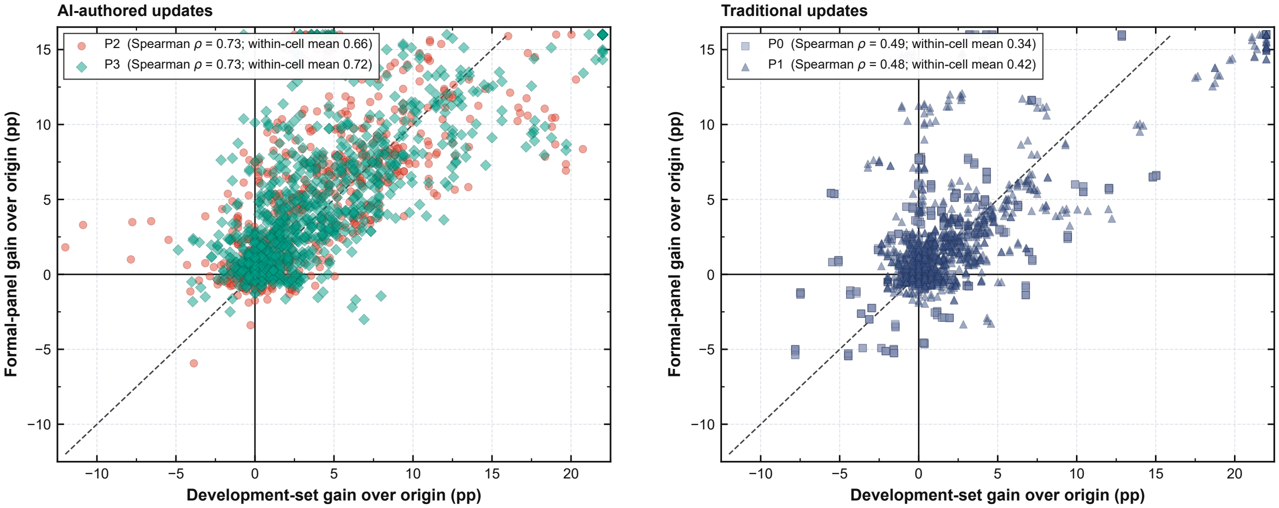


*Figure S5.* **Development-set gain vs. formal-panel gain over shared origin across all 4,064 primary-task runs.** AI-authored updates (`P2`, `P3`, left) show a stronger correlation between development and test gains ($\rho$=0.73) than traditional updates (`P0`, `P1`, right, $\rho$=0.48–0.49).

and covariance-aware primitives (`rms` in $> 75\%$ of proposals, `square`, `imp`, `cmean`, `ridge`, `tanh`), while adapting its choices to gradient availability (e.g., higher `square` and `rrms` usage under `P3` vs. higher `ridge` and `sridge` closed-form solvers under gradient-free `P2`).

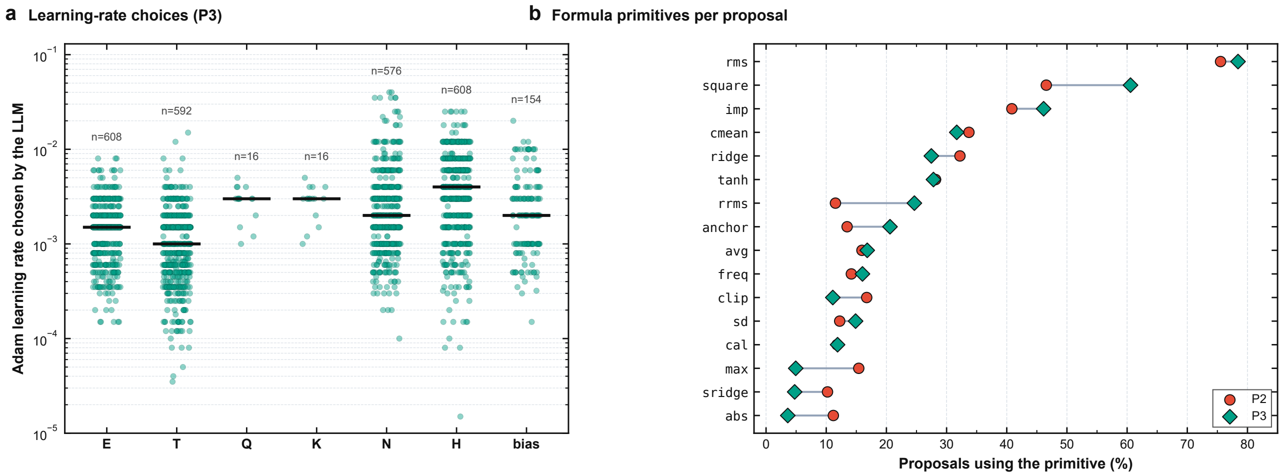



*Figure S6.* **Empirical anatomy of all 2,272 strict LLM proposals.** (**a**) Distribution of per-tensor Adam learning rates chosen by the LLM across all 2,570 `P3` gradient targets (horizontal black bars mark medians). (**b**) Frequency of the top 16 formula primitives across `P2` (coral circles) and `P3` (emerald diamonds).

**Two-Round Isolated Prompt Contract and Representative Proposal.** Every strict AI session receives (i) a Round-1 prompt specifying the exact task, backbone, arm (`P2` strictly forbidding derivatives/backpropagation; `P3` requiring explicit formula initialization followed by forced 32-step Adam on every designated tensor), allowed binary mask, fitting-set summary packet, and explicit prohibition against accessing historical scores, other arms, or formal panels; and (ii) a Round-2 verification prompt returning the single development receipt (access-probe status, actual changed tensor element counts, L2/max-abs deltas, development metric, and wall-clock time) strictly for receipt auditing without permitting candidate revision. A representative verified `P3` proposal (`01-ProtT5-P3-C1000`) is:

```
{"adam": [{"layer": 0, "rate": 0.0015, "tensor": "E"}],
 "balance": false, "fit_target": "raw",
 "limits": {"bias": 0.1, "body": 0.04, "head": 0.1},
 "order": "head_first",
 "writes": [{"layer": 0, "tensor": "E",
   "formula": "W0-0.05*(W0-clip(W0,-2*rms(W0),2*rms(W0)))"}]}
```

### F. Revisions, computing costs and verification records

**Local Bias-Fix Revisions (`06`, `10`) and `12B` Cleanup.** Table S14 records the exact before-and-after scores for the two locally revised four-arm blocks (`06-650-C1001` and `10-150-C1101`) where optional bias was held fixed across all four arms on the exact same panels and shared origins to resolve the two prior bias-gradient failures. On synthetic diagnostic `12B`, purging cross-task summary statistics from the fitting packet changed 116 of 244 configurations (56 `P2`, 60 `P3`; mean absolute shift 0.602 pp, max 3.994 pp; all 4 shared origins and all `P0`/`P1` baselines verified item-for-item identical). On `11B-35M-P3-C0001`, Round-2 automated checking falsely flagged an absolute norm cap; direct audit confirmed the actual parameter delta was $\approx 1.014\times$ origin norm (within the $1.5\times$ specification). Sensitivity checks excluding both revised blocks ($n=1,014$) or the `11B` block ($n=1,015$) leave all primary conclusions unchanged (Main Paper Table 2).

**Compute Costs and Cryptographic Isolation Receipts.** Tables S15–S16 and Figure S7 summarize all 100 newly sealed GPU execution jobs in the 20-task expansion (32 origin-forward, 34 development-query, and 34 formal-prediction jobs executed under isolated offline networking and Landlock 4 sandboxing on the 4-GPU node and idle-GPU locks on the 10-GPU node), totaling 8.72 GPU-hours ($31,388$ GPU-seconds), $130,568$ forward passes, and $1,156$ verified read-denial probes with zero breaches.

*Table S14.* Exact before-and-after audit of the two locally revised four-arm blocks on Tasks `06` and `10` (optional bias fixed across all four arms on identical panels and origins).

| Task | Backbone | Mask | Arm | Historical (%) | Revised (%) | $\Delta$ (pp) | Changed preds. |
|---|---|---|---|---:|---:|---:|---:|
| `06` | ESM-2 650M | `C1001` | `P0` | 85.12 | 85.00 | −0.125 | 1 |
| `06` | ESM-2 650M | `C1001` | `P1` | 80.62 | 80.88 | +0.250 | 2 |
| `06` | ESM-2 650M | `C1001` | `P2` | 84.00 | 83.88 | −0.125 | 13 |
| `06` | ESM-2 650M | `C1001` | `P3` | failed | 76.38 | – | – |
| `10` | ESM-2 150M | `C1101` | `P0` | 68.33 | 68.40 | +0.067 | 3 |
| `10` | ESM-2 150M | `C1101` | `P1` | 68.46 | 68.46 | +0.000 | 0 |
| `10` | ESM-2 150M | `C1101` | `P2` | 74.93 | 69.00 | −5.930 | 194 |
| `10` | ESM-2 150M | `C1101` | `P3` | failed | 67.86 | – | – |

*Table S15.* Compute and isolation-probe summary across the 100 newly sealed execution jobs in the 20-task expansion, broken down by stage.

| Stage | Jobs | Re-attempted | Forward passes | Denial probes | GPU-s (total) | GPU-s (median) |
|---|---:|---:|---:|---:|---:|---:|
| Origin forward | 32 | 6 | 536 | 332 | 1,047 | 24.5 |
| Development query | 34 | 17 | 97,186 | 392 | 19,673 | 381.7 |
| Formal prediction | 34 | 10 | 32,846 | 432 | 10,667 | 265.4 |
| **Total** | 100 | 33 | 130,568 | 1,156 | 31,388 | 158.9 |

*Table S16.* GPU-hour breakdown of the 100 newly sealed expansion jobs by PLM backbone and execution stage.

| Backbone | Jobs | Forward passes | GPU-h (origin) | GPU-h (dev) | GPU-h (predict) |
|---|---:|---:|---:|---:|---:|
| ESM-2 35M | 24 | 27,999 | 0.02 | 0.44 | 0.13 |
| ESM-2 150M | 26 | 34,338 | 0.03 | 0.80 | 0.39 |
| ESM-2 650M | 26 | 40,232 | 0.09 | 2.07 | 1.03 |
| ProtT5-XL | 24 | 27,999 | 0.15 | 2.15 | 1.42 |

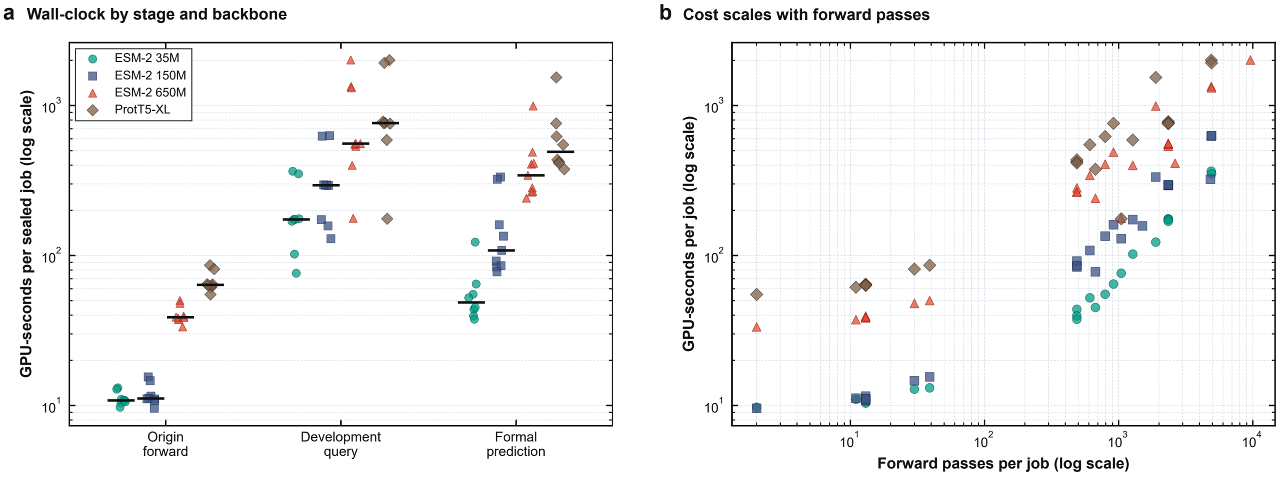


*Figure S7.* **Compute profiling across the 100 newly sealed GPU jobs.** (**a**) Wall-clock GPU-seconds per job by stage and PLM backbone (black bars mark medians). (**b**) Log-log scaling of job wall-clock time against forward passes across all four backbones.

**Scope of the verification records.** The supplementary tables report aggregate results from the evaluation. The underlying records are described here to distinguish the scope of the checks from the contents of this supplement.

- **Evaluation workbook.** The 17-sheet workbook used in the study records task definitions, paired comparisons, marginal differences, revisions, sub-panel results, 2,272 LLM proposals and 100 execution receipts.
- **Recorded timestamps and digest.** The evaluation was sealed at 21:32:07 and unsealed at 21:32:15 on 17 December 2026 (UTC+8). The recorded SHA-256 digest is `f5bfc84a9a0b00b1eddd3e9a82799b4111418d7887d45d63c8fda70c8c586958`.
- **Prediction checks.** The reported CPU checks covered 2,103,363 predictions in the expansion and 1,644,092 in the nine-task core, totaling 3,747,455 predictions with no recorded mismatches.

### G. Explicit 20-Task Matched LP-FT Control

To test whether the advantage of forced-gradient LLM editing (`P3` at $T{+}H$) over 32-step gradient baselines (`B4`/`B5`/`B6`) reduces to a generic closed-form ridge warm start before 32 Adam steps, we executed a sealed, CPU-verified explicit LP-FT control across all 20 tasks and all 4 PLM backbones (80 task–backbone pairs, seed `760`, identical 32 mini-batches, Adam $\beta_1{=}0.9, \beta_2{=}0.999, \epsilon{=}10^{-8}$, zero weight decay, dropout off, RMS-scaled learning rates $0.001\,\mathrm{rms}(W_0)$ on $T$ and $0.01\,\mathrm{rms}(W_0)$ on $H$/bias, no validation tuning). Table S17 reports all 20 per-task scores comparing `P3` ($T{+}H$) against structure-matched ridge-initialized LP-FT at $T{+}H$ and $H$, alongside the 9-task `B2`-initialized LP-FT control (71.760%).

*Table S17.* Complete 20-task comparison of fixed $T{+}H$ `P3` against explicit structure-matched LP-FT ($T{+}H$ and $H$) under the identical 32-step Adam budget (%; Task `15` in raw log-error ↓).

| ID | Task | Metric | `P3` ($T{+}H$) | LP-FT ($T{+}H$) | LP-FT ($H$) | `P3`−LP-FT | W/T/L |
|---|---|---:|---:|---:|---:|---:|---:|
| `01` | Secondary-structure boundary | Acc. | 61.958 | 63.625 | 63.104 | −1.667 | 0/0/4 |
| `02` | Intra-chain long-range contact | Acc. | 80.182 | 78.419 | 78.312 | +1.763 | 4/0/0 |
| `03` | Solvent-accessibility ranking | Acc. | 71.060 | 71.720 | 71.620 | −0.660 | 1/0/3 |
| `04` | Intra-chain missing coordinates | Acc. | 74.297 | 66.828 | 66.872 | +7.469 | 4/0/0 |
| `05` | Glycine backbone $\phi$ angle | Acc. | 79.371 | 77.582 | 77.365 | +1.789 | 4/0/0 |
| `06` | GO binding keyword | Acc. | 82.344 | 84.250 | 83.969 | −1.906 | 1/0/3 |
| `07` | Local SS label set[*] | Set acc. | 44.000 | 30.750 | 30.813 | +13.250 | 4/0/0 |
| `08` | Fold classification (1,179 cls) | Acc. | 48.419 | 35.341 | 35.844 | +13.078 | 4/0/0 |
| `09` | Cytoplasmic annotation | Bal. acc. | 71.241 | 70.430 | 70.358 | +0.811 | 4/0/0 |
| `10` | Cross-cell-line melting temp. | Acc. | 71.546 | 68.784 | 68.632 | +2.763 | 4/0/0 |
| `11` | Fragment solvent exposure | Bal. acc. | 67.235 | 64.643 | 65.249 | +2.592 | 4/0/0 |
| `12` | AA-type count ranking (synth.) | Acc. | 75.188 | 69.951 | 69.932 | +5.237 | 4/0/0 |
| `13` | Rare $3_{10}$-helix detection[*] | Bal. acc. | 59.102 | 52.380 | 54.027 | +6.722 | 4/0/0 |
| `14` | Known-protein novel PPI pair | Acc. | 67.313 | 67.969 | 67.969 | −0.656 | 0/0/4 |
| `15` | Bounded intra-chain distance[†] | LogErr↓ | 0.08159 | 0.08968 | 0.08921 | +0.00809 | 3/0/1 |
| `16` | Crystal $B$-factor comparison | Acc. | 83.406 | 74.563 | 74.281 | +8.844 | 4/0/0 |
| `17` | Ligand-binding site (8-way) | Acc. | 74.500 | 74.938 | 74.656 | −0.438 | 2/0/2 |
| `18` | Adjacent-Ser phosphosite loc. | Acc. | 79.676 | 79.382 | 79.412 | +0.294 | 1/0/3 |
| `19` | Local bending (neighbor ref.) | Acc. | 68.354 | 66.191 | 66.364 | +2.163 | 3/0/1 |
| `20` | Non-local packing comparison | Acc. | 66.219 | 62.344 | 62.406 | +3.875 | 4/0/0 |
| **Primary 18 pct. tasks (excl. `12`, `15`)** | | | **69.457** | **66.119** | **66.181** | **+3.338** | **13/0/5** |
| 19 pct. tasks (incl. `12`; excl. `08`: +2.903) | | | 69.759 | 66.320 | 66.378 | +3.438 | 14/0/5 |
| 9-task baseline subset (Matched / `B2`-init: 71.760) | | | 71.158 | 68.553 | 68.453 | +2.605 | 6/0/3 |

[†]Task `15` reports log-error (↓) and improvement (LP-FT − P3); across all 20 tasks, `P3` wins 15/0/5 tasks (59/0/21 task–backbone pairs). [*]On Tasks `07`/`13`, recomputed ridge warm-start hashes were identical across $H$ and $T{+}H$ but differed from archived `P0` hashes; excluding Tasks `07`/`13` leaves +2.668 pp across the remaining 17 pct. tasks.
